# Fast and Accurate Peptidome-Wide Prediction of TCR Cross-Reactive HLA-Presented Peptides with SCoPE^TCR^

**DOI:** 10.64898/2026.12.14.773932

**Authors:** King Ifashe, Alexander Greenshields-Watson, Keir Barnbrook, Ricardo A. Fernandes, Stephen Harper, Charlotte M. Deane, Matteo Cagiada

## Abstract

T cell receptor (TCR) cross-reactivity presents a major safety challenge for engineered immunotherapies, yet identifying potential off-target peptides remains difficult. Here, we introduce SCoPE^TCR^ (Structure-Based Classifier of TCR Peptide Epitopes), a framework integrating peptide backbone conformation and sequence similarity to prioritise cross-reactive candidates across the HLA-A*02:01-restricted human peptide repertoire. We mapped 180,644 predicted 9-mer pHLA complexes into conformational clusters, which SCoPE^TCR^ uses to identify and rank potential cross-reactive candidates based on conformational and BLOSUM62 sequence similarity. Validation across known TCR cross-reactivity systems showed that SCoPE^TCR^ recovered experimentally confirmed off-targets, including sequence-divergent structural mimics. Experimental evaluation across three TCR systems demonstrated that SCoPE^TCR^ can guide candidate selection for experimental testing, enriching for cross-reactive peptides and retaining binders deprioritised by sequence-based prediction. Furthermore, mapping experimental binding onto the structural and chemical similarity landscape revealed differences in the breadth of cross-reactivity between TCRs. Overall, by extending off-target screening beyond sequence similarity alone, SCoPE^TCR^ provides a scalable framework for more comprehensive preclinical safety assessment of engineered TCR therapeutics. SCoPE^TCR^ is openly available on GitHub (https://github.com/oxpig/ScopeTCR) and through a web application (https://scope-tcr.opig.stats.ox.ac.uk/).

## 1 Introduction

T cells are the central effectors of adaptive immunity, coordinating cellular immune responses that are essential for host defences against foreign pathogens and cell malignancies [1, 2, 3]. In the 1970s, researchers identified CD8+ T cells as the main cytotoxic population responsible for eliminating compromised cells through several distinct pathways [4, 5, 6, 7, 8]. These functional capabilities of CD8+ T cells have made them attractive modalities for pathogen- and tumour-specific adoptive cell therapies [9]. The ability of CD8+ T cells to distinguish between healthy and compromised cells is critical to their function [1, 2, 3]. This recognition process relies on molecular recognition mechanisms mediated by their antigen receptor complex, termed the T Cell Receptor–peptide–Major Histocompatibility Complex (TCR-pMHC) [10, 11]. In humans, MHC molecules are encoded by the human leukocyte antigen (HLA) system and are commonly referred to as HLA molecules. A single TCR has been theoretically estimated to recognise between 10^4^ and 10^6^ different pHLAs, a phenomenon known as TCR cross-reactivity [12, 13]. However, TCR cross-reactivity is constrained by conserved peptide recognition motifs, allowing TCRs to recognise diverse peptide sequences while maintaining specificity for key antigenic features [14]. This cross-reactivity is immunologically necessary, as the diversity of potential peptide–HLA complexes vastly exceeds the number of unique TCRs present within an individual [12, 13, 15, 16]. While the repertoire of naturally presented self and foreign peptides is far smaller than this theoretical peptide universe, TCR cross-reactivity remains an intrinsic feature of adaptive immunity and a key safety consideration in the development of TCR-based therapies.

A central safety task in engineering a therapeutic TCR is therefore to identify all off-target self-peptides the TCR may cross-react with on healthy tissue [9, 17]. The consequences of incomplete off-target characterisation were illustrated in the 2013 MAGE-A3 adoptive T-cell transfer trial [18]. An affinity-enhanced TCR targeting EVDPIGHLY, an HLA-A*01:01-restricted peptide derived from the cancer-testis antigen MAGE-A3, cross-reacted with ESDPIVAQY, a peptide derived from titin, a structural protein expressed in cardiac and skeletal muscle, resulting in fatal cardiac toxicity in two patients [18]. The two peptides shared only five of nine residues, forming a common EXDPIXXXY motif, a case of structural molecular mimicry that standard preclinical screening including sequence homology searching and normal primary cell panels failed to detect [19]. This failure highlighted significant limitations of predictive approaches used at the time in preclinical screening.

To avoid similar outcomes, a range of computational methods have been developed since, although each carries important conceptual and practical limitations [20]. These approaches can be broadly divided into repertoire-based clustering methods and TCR-pHLA interaction predictors, which take fundamentally different inputs and address different questions. Repertoire-based approaches such as `GLIPH` [21] and `TCRdist` [22] infer shared antigen recognition from similarities between TCR sequences, most commonly CDR3 motifs, without reference to any specific peptide. Machine learning approaches including `TEINet` [23], `MixTCRpred` [24], and `NetTCR-struc` [25] instead predict whether a given TCR will bind to a specific pHLA complex, but these models are typically trained on TCRs mapped to a single antigen and perform poorly at predicting binding to off-target peptides outside that training distribution. Both classes of method share a TCR-centric perspective, starting from a receptor and asking which antigens it might recognise, and none are designed to return the full set of peptides a given target might cross-react with, which is the question that matters for anticipating off-target toxicity [20, 26].

As an alternative, peptide-centric approaches aim to identify peptide mimics and potential off-target antigens for a given target peptide, regardless of which TCR is under investigation, enabling a more comprehensive assessment of therapeutic safety.

Recent approaches such as BATMAN [26] and EpiTox [27] have begun to address the peptide-centric side of this problem directly. BATMAN uses a large mutational-scanning dataset (BATCAVE, comprising over 22,000 TCR-peptide pairs across 151 TCRs and 25 epitopes) to learn which peptide positions and substitutions a given TCR tolerates, and recovers known off-targets such as the MAGE-A3/titin pair with higher accuracy than existing TCR-pHLA predictors [26]. This approach, however, still requires mutational scanning data for the specific TCR under investigation and predicts tolerance to point substitutions of a known target peptide, rather than searching the broader peptidome for conformationally similar mimics. EpiTox instead searches the human proteome directly for peptides that resemble a known therapeutic target, combining sequence similarity, predicted HLA binding, physicochemical similarity, human genetic variation, and existing experimental evidence into a ranked list of candidate off-targets. Applied retrospectively to MAGE-A3, EpiTox recovered 18 of 19 previously reported off-target peptides and experimentally confirmed 36 additional cross-reactive peptide-HLA complexes from 373 candidates, including three arising only from population genetic variants [27]. However, EpiTox remains dependent on an initial sequence-similarity search, meaning highly sequence-divergent off-targets that fall outside predefined similarity thresholds may be excluded before downstream prioritisation.

While these approaches represent advances towards peptide-centric screening, the field remains comparatively underdeveloped, particularly in cases where structural mimicry rather than sequence similarity drives recognition. Beyond the MAGE-A3/titin case [18], crystallographic studies have shown that TCRs targeting the same NY-ESO-1 epitope can recognise distinct off-target repertoires depending on the peptide conformation engaged [28]. Current structure-based approaches to detect cross-reactive peptides use molecular dynamics or physics-based energy functions to provide detailed mechanistic insight into conformational dynamics and binding mechanisms, but these are too computationally expensive for proteome-scale screening [29, 30, 31].

Across most of the previously described approaches, molecular mimicry is considered primarily through sequence similarity and physicochemical descriptors rather than the peptide’s predicted three-dimensional conformation. However, structural mimicry is inherently geometric, and sequence-divergent peptides can present similar backbone conformations to a TCR. Directly searching the peptidome by peptide backbone conformation therefore addresses a dimension of off-target discovery not explicitly captured by existing peptide-centric approaches. We hypothesised that screening the predicted human peptidome by backbone conformation would recover cross-reactive peptides that may be missed by sequence- and physicochemical-based methods.

We developed SCoPE^TCR^ (Structure-Based Classifier of TCR Peptide Epitopes) to identify potential cross-reactive peptides by combining backbone geometry and sequence similarity across the HLA-A*02:01-restricted human peptidome. We first benchmarked four structure prediction tools against experimental pHLA-A*02:01 structures and selected Boltz-1 [32] to predict 180,644 peptide structures, which we organised into 150 conformational clusters. SCoPE^TCR^ then maps a target peptide to its nearest cluster, retrieves candidates from conformationally adjacent clusters, and prioritises them into cross-reactivity risk tiers using backbone angular distance and sequence similarity for experimental testing.

Validation across multiple TCR-pHLA systems showed that SCoPE^TCR^ recovered known cross-reactive peptides, including sequence-divergent structural mimics. Experimental testing across three additional TCR systems further demonstrated its ability to prioritise reactive peptides overlooked by sequence-based prediction and reveal receptor-specific differences in cross-reactivity. To our knowledge, SCoPE^TCR^ is the first proteome-scale framework using predicted pHLA backbone conformations to prioritise potential off-targets, supporting preclinical safety screening of HLA-A*02:01-restricted engineered TCRs.

## 2 Results

We developed SCoPE^TCR^ to identify potential off-target peptides by combining the proteome-scale HLA-A*02:01 conformational landscape with a sequence similarity measure. The framework maps a query peptide onto this landscape, retrieves structurally related candidates, and prioritises them using backbone and sequence similarity for cross-reactivity screening (Figure 1).

**Figure 1:**
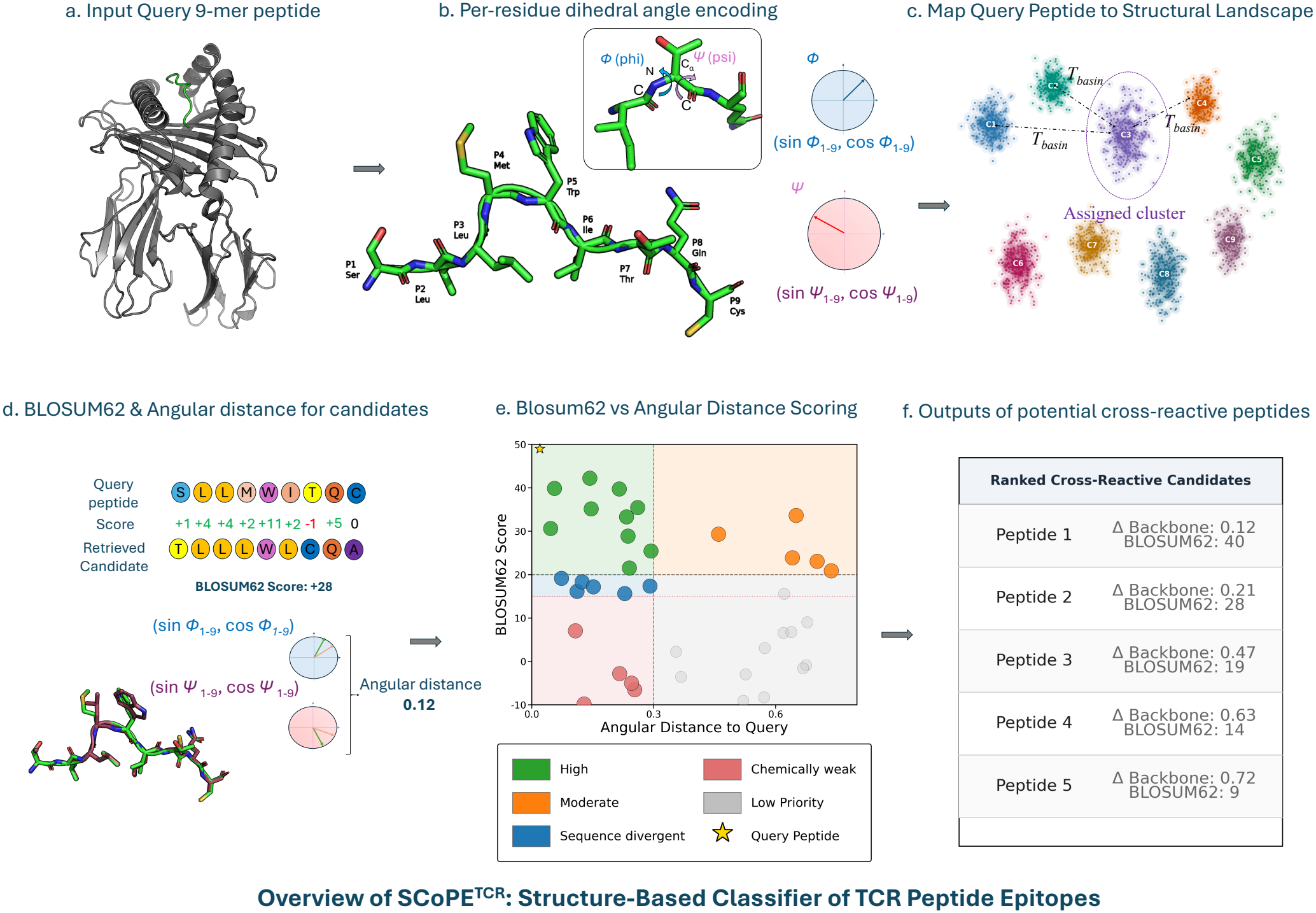
Overview of SCoPE^TCR^. (1) Input query 9-mer peptide structure. (2) Backbone *ϕ*/*ψ* angles are encoded as sine and cosine values, forming a 36-dimensional feature vector. (3) The query is mapped onto the conformational landscape of 180,644 HLA-A*02:01-restricted peptides, retrieving candidates from clusters within *T*_basin_. (4) Retrieved candidates are scored by BLOSUM62 similarity and angular distance to the query. (5) Candidates are classified into priority regions based on structural and sequence similarity. (6) A ranked candidate list is generated for experimental testing.

### 2.1 Backbone Similarity Provides a Structural Feature for Cross-Reactive Peptide Prioritisation

Generating a reliable proteome-wide structural landscape requires accurate and scalable pHLA-A*02:01 structure prediction. We therefore benchmarked AlphaFold-3 [33], Boltz-1 [32], Chai-1 [34], and AlphaFold2 [35] via ColabFold [36] against experimentally resolved pHLA-A*02:01 structures using peptide backbone RMSD (Å) (Eqn 1) and dihedral angular distance (*d*_ang_) (Eqns 2–5). *d*_ang_ quantifies backbone *ϕ*/*ψ* dihedral angle differences, with lower values indicating greater similarity. It is a dimensionless metric based on the sine and cosine representation of the dihedral angles across positions P1–P9 [37]. From the benchmarking results, we selected Boltz-1 for all subsequent pHLA-A*02:01 structure predictions due to its competitive backbone prediction accuracy, alongside its open-source availability, permissive usage terms, and computational scalability (Figure S1; Table S1; Appendix A.1).

We next investigated the relationship between peptide backbone conformation and TCR cross-reactivity. TCRs can recognise sequence-diverse peptides through different recognition mechanisms, with cross-reactivity varying between receptors [38] and tolerating differences in HLA-bound peptide conformations [39]. We therefore investigated whether peptide backbone geometry could complement sequence similarity in off-target screening.

To assess whether a structural signal was present in experimentally characterised systems, we predicted the HLA-bound structures of target and known cross-reactive peptides across six TCR systems and compared their backbone conformations. These systems comprised TCRs of different origins and engineering histories, including the allo-derived receptors 7B5 [40] and A23 [41], the mouse-derived AFP158 TCR transferred into human T cells [42], the thymus-selected tumour-reactive JKF6 TCR [43], and the MAGE-A3- and NY-ESO-1-reactive TCR systems [44, 45, 46]. Structure prediction was necessary because only 2 of 12 known cross-reactive peptides had experimentally resolved MHC class I-bound structures in the PDB, both from JKF6. Although these six systems may not represent the full diversity of TCR cross-reactivity, they allowed us to assess whether known cross-reactive peptides occupy similar backbone conformations suitable for structure-based retrieval.

For each target and off-target pair, we quantified backbone similarity using the previously defined angular distance *d*_ang_, with lower values indicating greater conformational similarity. Across the six systems, we found that known cross-reactive peptides generally occupied a compact range of backbone conformations relative to their corresponding targets, with *d*_ang_ values ranging from 0.05 to 0.29 (Figure 2a–f). A23 off-targets had *d*_ang_ values of 0.10–0.11, while JKF6 and MAGE-A3 off-targets ranged from 0.06–0.09 and 0.10–0.17, respectively. We also observed greater conformational variation for AFP158, for which the *d*_ang_ of known cross-reactive peptides extended to 0.29.

**Figure 2:**
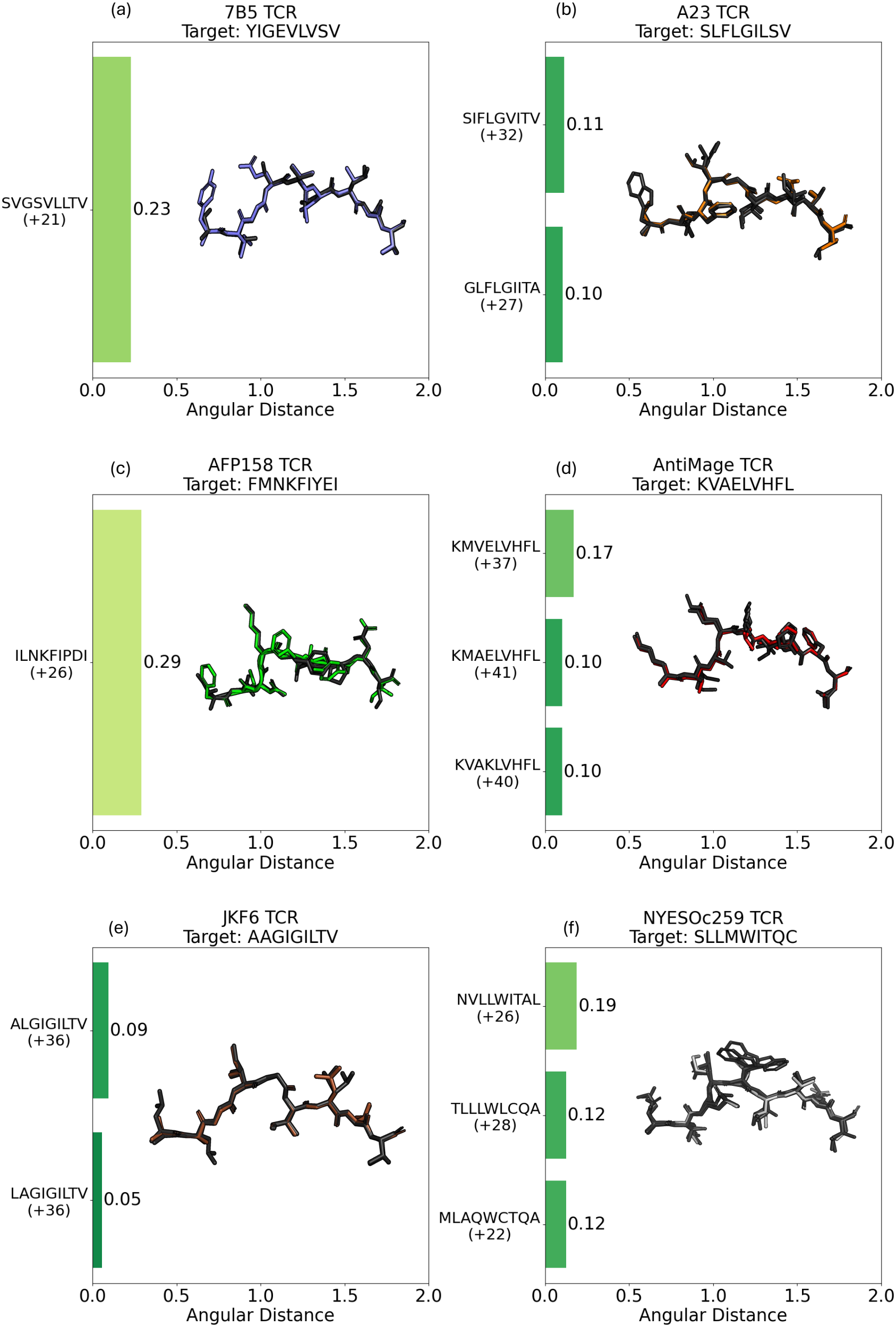
Backbone angular distances between target and known cross-reactive peptides across six TCR systems. Horizontal bars show angular distance calculated from backbone *ϕ* and *ψ* dihedral angles at positions P1–P9, with lower values indicating more similar backbone conformations. Unweighted BLOSUM62 scores relative to the target are shown in brackets. Peptides are ranked by increasing angular distance within each system. (a) 7B5 (YIGEVLVSV, *n* = 1). (b) A23 (SLFLGILSV, *n* = 2, range 0.10–0.11). (c) AFP158 (FMNKFIYEI, *n* = 1). (d) AntiMage (KVAELVHFL, *n* = 3, range 0.10–0.17). (e) JKF6 (AAGIGILTV, *n* = 2, range 0.06–0.09). (f) NYESOc259 (SLLMWITQC, *n* = 3, range 0.12–0.19).

We note that backbone similarity alone does not imply TCR cross-reactivity. In the experimental TCR systems described above, some non-activating peptides showed high structural similarity alone, or high sequence similarity alone, or high similarity on both axes (Figure S2; Appendix A.2). Thus, structural and sequence similarity capture distinct properties, but even their combination does not guarantee TCR recognition. Nevertheless, known cross-reactive peptides consistently adopted backbone conformations close to their targets, even when sequence similarity was low. We therefore used backbone similarity as a feature for prioritising potential cross-reactive peptides rather than as a predictor of recognition.

### 2.2 The HLA-A*02:01 Peptidome Organises into 150 Well-separated Conformational Clusters

Having established that known cross-reactive peptides often adopt backbone conformations similar to their targets, we investigated whether the HLA-A*02:01 peptidome could be organised into a proteome-wide conformational landscape for cross-reactivity screening.

We first clustered peptide backbone *ϕ*/*ψ* angles using Gonzalez *k*-centre clustering with medoid refinement [47] (Eqns 6–9). Across our six TCR systems, known cross-reactive peptides generally occupied the same or adjacent clusters as their targets (Figure S3; Appendix A.3). We then extended this analysis to the human proteome, identifying 180,644 unique HLA-A*02:01-restricted 9-mer peptides using UniProt [48], NetMHCpan 4.0 [49], and HLA-ATLAS [50] (Figure S4; Appendix A.4). We checked the quality of the predicted structures and found that those with lower quality scores were predominantly HLA-ATLAS peptides containing proline at anchor positions P2 or P9, rather than prediction failures (Figure S5; Figure S6; Appendix A.5).

We next organised the 180,644 peptide conformational landscape into 150 clusters, revealing a dominant central basin of common HLA-A*02:01-compatible backbone geometries and smaller satellite clusters representing rarer conformations (Figure 3a). The twelve largest clusters contained approximately 80% of the 180,644 peptides, while the remaining 138 captured less frequent conformations not easily distinguishable in UMAP. Although the UMAP projection suggested a continuous conformational landscape, *k*-medoids clustering defined discrete boundaries for cluster membership. Increasing the number of clusters beyond 150 mainly subdivided the dominant cluster without improving resolution elsewhere (Figure S7A–C; Appendix A.6).

**Figure 3:**
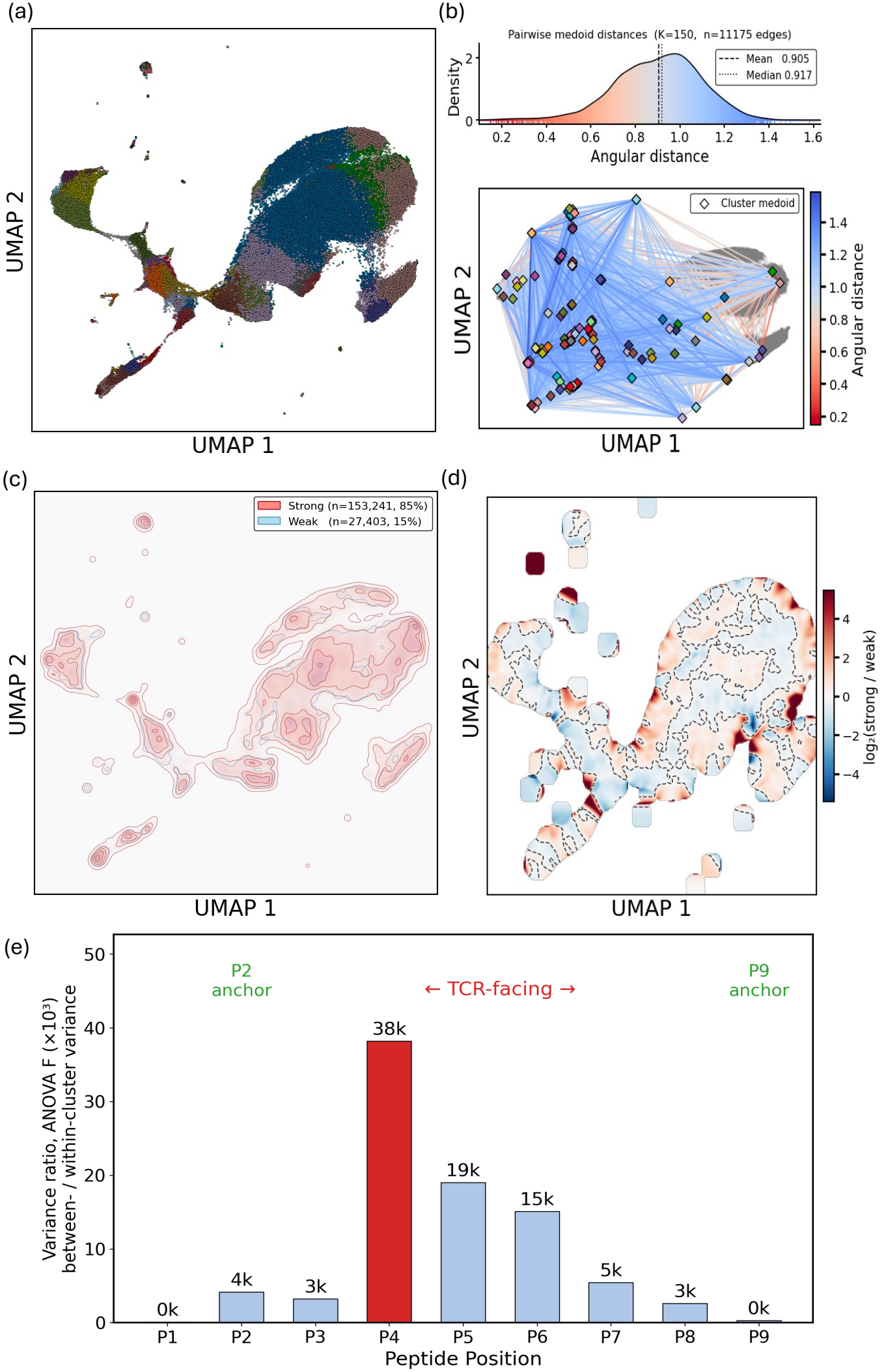
Structural clustering of 180,644 pHLA-A*02:01 conformations. UMAP projections were generated from 36-dimensional sine and cosine features of backbone *ϕ*/*ψ* angles across nine peptide positions. **(a)** Points coloured by cluster assignment (*k* = 150). **(b)** All 11,175 pairwise medoid edges coloured by angular distance. Diamonds represent medoids, with short-range edges (red; *d*_ang_ *≲* 0.35) connecting adjacent clusters and long-range edges (blue; *d*_ang_ *≳* 1.0) connecting central and peripheral clusters. **(c)** Class-normalised kernel density estimates for strong (red) and weak (blue) binders. **(d)** Dominance ratio map, log_2_(*ρ*_strong_*/ρ*_weak_), showing enrichment for strong (red) and weak (blue) binders. **(e)** Position-wise cluster discrimination measured by ANOVA F-ratios summed across the four dihedral-angle features (sin *ϕ*, cos *ϕ*, sin *ψ*, cos *ψ*) at each peptide position. Values are shown in units of *×*10^3^.

The 150 cluster medoids spanned a broad conformational range, with pairwise angular distances of 0.15–1.58 (mean 0.91) and peripheral satellite clusters showing the greatest divergence (Figure 3b). This indicates broad coverage of common and rare HLA-A*02:01 backbone conformations. Using class-normalised kernel density estimation [51], we found that strong and weak binders occupied overlapping conformational regions, with no subspace exclusively enriched for weak binders (Figure 3c, d), suggesting that backbone geometry alone does not determine binding affinity.

We next assessed the contribution of each backbone position to cluster separation by calculating one-way ANOVA *F* coefficients [52]: position-wise variance ratios that enabled the comparison of variance in backbone dihedral angles between and within clusters. Higher values indicate greater cluster discrimination, while lower values indicate weaker separation. Central positions P4, P5, and P6 showed the highest ratios, whereas HLA-A*02:01 anchors P2 and P9 contributed less (Figure 3e), indicating that central backbone variation primarily defines cluster identity.

Furthermore, amino acid composition reflected these structural differences. Clusters 98 and 116 contained 32% and 51% proline at P5, respectively, while cluster 45 contained 61% glycine (Figure S7d). The cluster 45 medoid exhibited a positive P5 *ϕ* angle of +69°, consistent with glycine’s conformational flexibility (Figure S7e; Appendix A.6), demonstrating the contribution of central residue-dependent backbone geometry to cluster identity.

Finally, we assessed whether the proteome-wide landscape preserved known cross-reactive relationships. Most off-target peptides co-clustered with their targets despite sequence differences (Figure S8a–e), with target-to-off-target angular distances of 0.06–0.39 and off-target-to-medoid distances of 0.10–0.27 (Table S2). These findings demonstrate that the landscape preserves known cross-reactive relationships, supporting proteome-wide candidate retrieval.

### 2.3 SCoPE^TCR^ Defines a Conformational Search Space for Cross-Reactive Peptide Retrieval

The central challenge presented in this work is identifying peptides recognised by the same TCR, including cross-reactive peptides with low sequence similarity. To move towards this goal, we developed SCoPE^TCR^ (Figure 1), a framework that retrieves candidate off-target peptides from the conformational landscape (Figure 3a–e) and prioritises them by backbone angular distance and pairwise sequence similarity to the query, where the latter is computed using the BLOSUM62 substitution matrix (Eq. 14).

First, we evaluated SCoPE^TCR^ retrieval, the process of selecting structurally similar peptides from the conformational landscape, by assessing whether experimentally validated off-target peptides co-clustered with their targets across the six TCR systems. Most known off-target peptides co-clustered with their targets, although Anti-MAGE-A3 off-targets occupied adjacent clusters (Figure S8a–f). We therefore optimised candidate retrieval by defining a conformational basin comprising all clusters whose medoids fell within 0.45 of the target cluster medoid, capturing all known off-target peptides and excluding peptides from the remaining clusters. We used whole-peptide angular distance as a general metric that inherently captures variation at TCR-facing positions P4–P6, which drive cluster separation more than HLA anchors P2 and P9 (Figure 3e). This retrieved 4–11 of the 150 clusters per TCR system, with excluded medoids showing greater angular distances (Figure S9). Retrieved peptides showed lower target angular distances than excluded peptides (Figure 4a–f).

**Figure 4:**
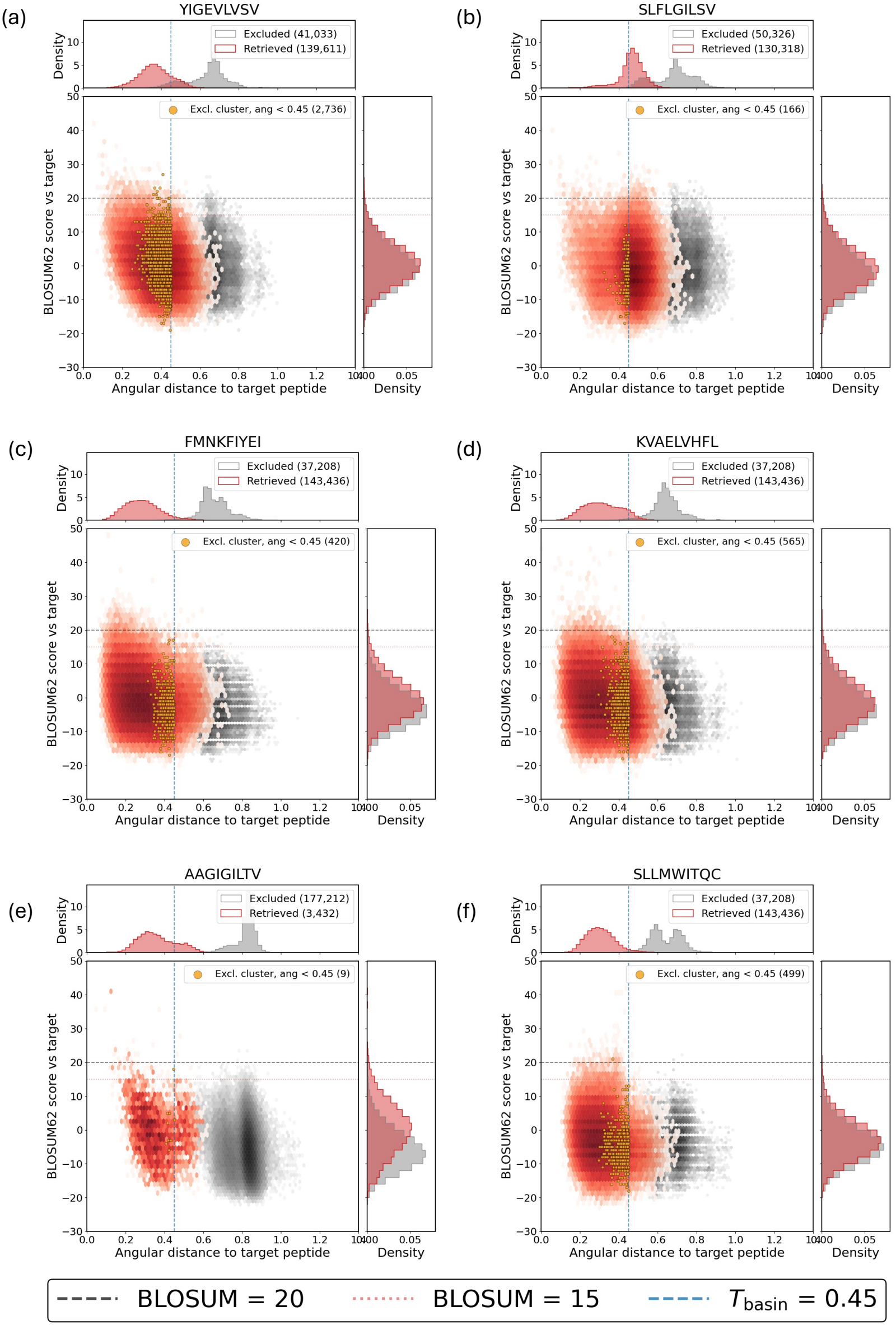
Joint distributions of angular distance and BLOSUM62 similarity for retrieved and excluded peptides across six TCR control systems. Each panel shows all 180,644 HLA-A*02:01 peptides scored by angular distance to the target (*x*-axis) and BLOSUM62 similarity (*y*-axis). Retrieved peptides (red) belong to clusters whose medoids lie within an angular distance of 0.45 from the target cluster medoid, while excluded peptides are shown in grey. Amber points represent excluded peptides with individual angular distances below 0.45. Marginal distributions show angular distance (top) and BLOSUM62 scores (right). Vertical lines mark the angular distance threshold of 0.45, while horizontal lines mark BLOSUM62 scores of 15 and 20. Retrieved and excluded peptide counts are shown for each target.

The basin was also consistent with experimentally observed backbone variability. Across 84 peptide sequences represented by multiple crystal structures, most conformational differences remained within *d*_ang_ = 0.45, including comparisons between TCR-bound and pHLA-only structures (Figure S10; Appendix A.9). This supports the threshold as sufficiently broad to accommodate much of the conformational variability associated with peptide binding and TCR engagement [53, 54].

We next compared BLOSUM62 sequence similarity between the retrieved and excluded peptides. Both populations showed substantial overlap in BLOSUM62 scores between *−*10 and 10, but their distributions diverged around BLOSUM62 scores of 15–22, with retrieved peptides extending to higher sequence similarities to the target peptide (Figure 4a–f). Structural retrieval therefore captured peptides with a high BLOSUM62 sequence similarity to the target peptide while retaining sequence-divergent candidates. We consequently combined angular distance and BLOSUM62 sequence similarity in a two-dimensional space for candidate prioritisation.

Finally, the proportion of peptides from excluded clusters that individually fell within the angular distance threshold ranged from less than 0.1% to 6.7%, despite their cluster medoids lying outside it. Of these, 97%–99% had BLOSUM62 scores below 15, indicating that most structurally close peptides missed by cluster-level retrieval also had low BLOSUM62 sequence similarity. Together, these findings demonstrate that SCoPE^TCR^ substantially narrows the candidate space while preserving structurally and sequence-similar peptides for cross-reactivity screening.

### 2.4 SCoPE^TCR^ Integrates Structural and Sequence Similarity to Recover Cross-Reactive Peptides

Having defined the structurally retrieved candidate space, we next established BLOSUM62 and angular distance thresholds for candidate prioritisation. As seen above, retrieved and excluded peptides overlapped at low BLOSUM62 scores but diverged around 15–22, with retrieved peptides extending to higher scores. We therefore used scores of 15 and 20 to define low, intermediate, and high BLOSUM62 sequence similarity. We similarly defined a structural threshold of 0.30, below which retrieved peptides were well separated from excluded peptides, whose overlap was confined to 0.30–0.45 (Figure 4a–f). This was consistent with the angular distances of known cross-reactive peptides, which were predominantly within 0.30 of their targets (Figure 2).

Combining these thresholds divided the SCoPE^TCR^ landscape into five priority regions. The *High-priority* region contained peptides with both high sequence and structural similarity (BLOSUM62 *≥* 20, *d*_ang_ *≤* 0.30), while the *Moderate-priority* region contained sequence-similar but structurally divergent peptides. The *Sequence-divergent* and *Chemically-weak* regions contained structurally similar peptides with decreasing BLOSUM62 sequence similarity, while the *Low-priority* region comprised peptides divergent on both axes.

All experimentally validated off-targets from the six TCR control systems fell within the High-priority region as illustrated for NYESOc259 targeting SLLMWITQC (Figure 5a) and the other test systems (Figure S11 and Appendix A.10).

**Figure 5:**
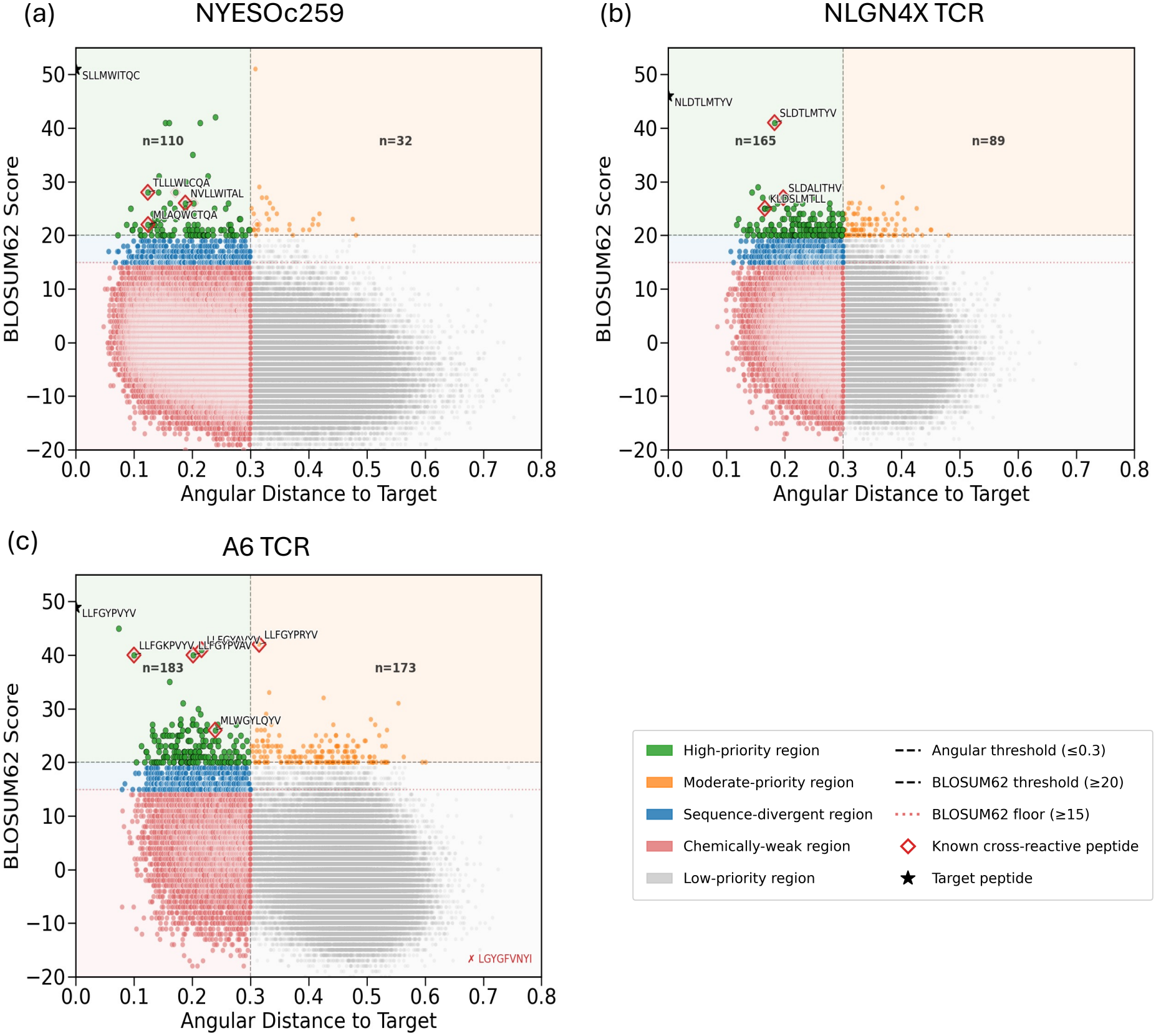
SCoPE^TCR^ prioritisation of cross-reactive peptides across three TCR systems. (a) NYESOc259 targeting SLLMWITQC. (b) NLGN4X targeting NLDTLMTYV, where all three validated off-targets were recovered within the High-priority region. (c) A6 targeting LLFGYPVYV, where five of six evaluated cross-reactive or altered peptide ligands were recovered. Each panel shows retrieved peptides scored by angular distance to the target (*x*-axis) and unweighted BLOSUM62 similarity (*y*-axis). Five priority regions are defined by BLOSUM62 and angular distance thresholds: High-priority (green; BLOSUM62 *≥* 20, *d*_ang_ *≤* 0.30), Moderate-priority (orange; BLOSUM62 *≥* 20, *d*_ang_ *>* 0.30), Sequence-divergent (blue; 15 *≤* BLOSUM62 *<* 20, *d*_ang_ *≤* 0.30), Chemically-weak (red; BLOSUM62 *<* 15, *d*_ang_ *≤* 0.30), and Low-priority (grey; BLOSUM62 *<* 20, *d*_ang_ *>* 0.30). Experimentally characterised peptides are shown as labelled diamonds, and target peptides as black stars.

To assess SCoPE^TCR^ generalisation beyond these control systems, we applied it to two independent published case studies: the NLGN4X TCR targeting NLDTLMTYV from Neuroligin-4 X-linked [55, 56], and the A6 TCR targeting the HTLV-1 Tax epitope LLFGYPVYV [57, 58, 59, 60].

For NLGN4X, SCoPE^TCR^ recovered all three validated off-targets, SLDTLMTYV, SLDALITHV, and KLDSLMTLL [56], within the High-priority region (Figure 5b). Notably, SLDALITHV remained structurally similar to the target (*d*_ang_ = 0.20) despite greater sequence divergence (BLOSUM62 = 27).

The A6 TCR recognises the HTLV-1 Tax peptide LLFGYPVYV and cross-reacts with yeast-derived MLWGYLQYV and the human self-peptide LGYGFVNYI [58, 57, 59], as well as synthetic Tax-derived variants [60]. SCoPE^TCR^ recovered five of six evaluated peptides, including the crystallographically validated MLWGYLQYV within the High-priority region (*d*_ang_ = 0.24, BLOSUM62 = 26), and the Tax-derived variants, although LLFGYPRYV fell within the Moderate-priority region (Figure 5c). The self-peptide LGYGFVNYI was absent from the initial dataset because NetMHCpan 4.0 did not predict HLA-A*02:01 binding.

Together, these independent case studies demonstrate the ability of SCoPE^TCR^ to recover experimentally characterised cross-reactive peptides across distinct TCR systems beyond those used to define the prioritisation thresholds.

### 2.5 SCoPE^TCR^ Guides Experimental Cross-Reactivity Screening Compared with a Sequence-Based Method

We evaluated SCoPE^TCR^ as a tool to prioritise potential off-target peptides for experimental testing across three TCR systems: NYESOc259 s2-a24b52 targeting SLLMWITQC, and two unrelated NYB TCRs, S1-a2b2 and s2-a21b6, targeting SLSKILDTV. Candidates were retrieved and prioritised by angular distance and BLOSUM62 similarity, with *d*_ang_ *≤* 0.30 defining high structural similarity and more divergent candidates representing regions of greater uncertainty.

We experimentally tested two 49-peptide panels, which we selected from the High-priority, Moderate-priority, and Sequence-divergent candidates predicted by SCoPE^TCR^. The first comprised 49 potential off-target peptides tested against NYESOc259 s2-a24b52, while a second set of 49 peptides was tested independently against both NYB TCRs. The corresponding pHLA complexes were generated using temperature-mediated peptide exchange with HLA-A*02:01 and assessed for TCR binding using bio-layer interferometry (Octet). Based on reference-subtracted binding responses, peptides were classified as binders (Y), weak binders (WB), or non-binders (N), with both binders and weak binders treated as positive cases for evaluating SCoPE^TCR^ predictions.

We also compared SCoPE^TCR^ against BATMAN [26], a sequence-based Bayesian model trained on BATCAVE, comprising over 22,000 TCR-peptide pairs. BATMAN uses positional weights and amino-acid substitutions to calculate peptide-to-index distances, with lower values predicting greater cross-reactivity. We used leave-one-TCR-out evaluation, excluding NYE-S1, NYE-S2, and NYE-S3 for NYESOc259, while both NYB TCRs were absent from BATCAVE and evaluated as unseen receptors.

#### 2.5.1 SCoPE^TCR^ Outperforms Sequence-Based Prediction on SLLMWITQC Cross-Reactive Peptides

For the NY-ESO-1-reactive TCR s2-a24b52, the 49-peptide panel contained 18 binders, 3 weak binders, and 28 non-binders. We assessed the High-priority region using precision (proportion of High-priority candidates that were experimentally positive) and recall (proportion of all positive peptides captured). Of the 10 High-priority peptides predicted by SCoPE^TCR^, 9 were positive, yielding 90% precision and 43% recall (Figure 6a). The remaining positive peptides were retrieved by SCoPE^TCR^ but fell within higher-uncertainty regions.

**Figure 6:**
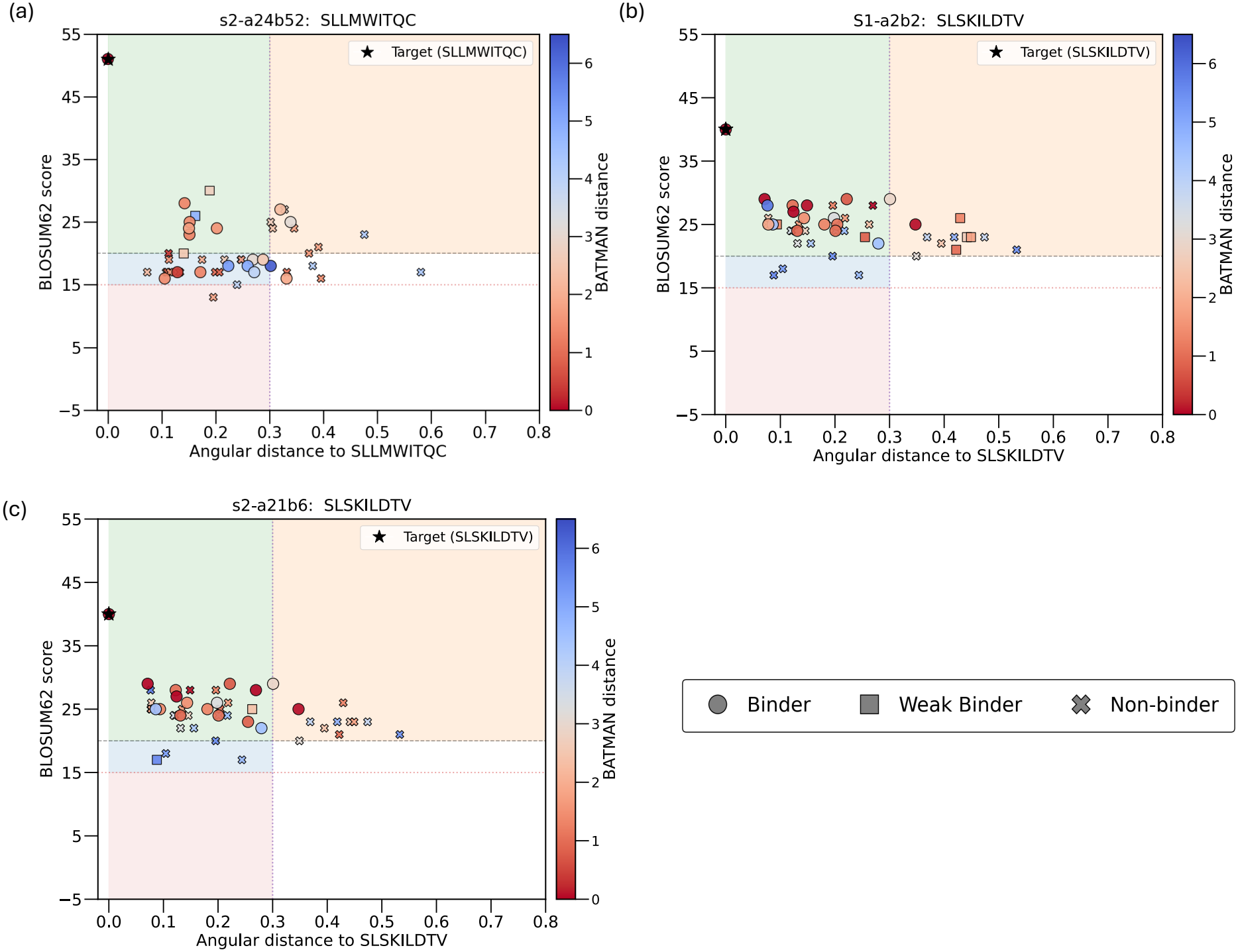
SCoPE^TCR^ structural landscapes and BATMAN predictions across three experimentally tested TCR panels. SCoPE^TCR^ landscapes are shown for NYESOc259 s2-a24b52, NYB S1-a2b2, and NYB s2-a21b6. Each point represents a panel peptide positioned according to its angular distance from the target peptide (x-axis) and BLOSUM62 score (y-axis). Marker shape indicates experimental outcome, with circles representing binders, squares weak binders, and crosses non-binders. Point colour represents BATMAN distance, with red indicating lower distances and greater predicted cross-reactivity and blue indicating higher distances and lower predicted cross-reactivity. Shaded regions indicate the SCoPE^TCR^ priority and uncertainty regions defined by structural and BLOSUM62 sequence similarity.

We found that BATMAN showed limited discrimination between binders and non-binders, with overlapping predicted distances (Figure 6a). Notably, SCoPE^TCR^ prioritised the weak binder SLALWVKQV (*d*_ang_ = 0.16), whereas BATMAN assigned a distance of 4.81, indicating low predicted cross-reactivity. Overall, SCoPE^TCR^ enriched reactive peptides within its High-priority region, while BATMAN showed limited discrimination.

#### 2.5.2 SCoPE^TCR^ Reveals Distinct Cross-Reactivity Profiles Across Unrelated TCRs

We next compared two unrelated affinity-enhanced NYB TCRs, S1-a2b2 (TRAV11*01/TRBV11-2*01) and s2-a21b6 (TRAV3*01/TRBV4-1*01), recognising the same target SLSKILDTV, to assess differences in cross-reactivity within a shared SCoPE^TCR^ landscape. S1-a2b2 showed higher target affinity (*K*_D_ = 18.9 pM) and recognised 24 of 49 peptides, whereas s2-a21b6 had lower affinity (*K*_D_ = 56.4 pM) and recognised 19.

For S1-a2b2, 18 of 24 positive peptides fell within the High-priority region, yielding 75% recall and 53% precision, with six extending into structurally divergent regions (Figure 6b). For s2-a21b6, 16 of 19 positives were High-priority, yielding 84% recall and 47% precision, with only three falling outside this region (Figure 6c). Despite sharing the same target, S1-a2b2 recognised a broader range of backbone conformations, whereas s2-a21b6 recognition was more structurally concentrated, demonstrating how SCoPE^TCR^ can reveal differences in cross-reactivity breadth between receptors.

BATMAN showed some discrimination between binders and non-binders for both NYB receptors, but failed to identify all reactive peptides. SCoPE^TCR^ retained experimentally positive candidates that received high BATMAN distances, including SLSKITTTV and SLTKALSTV for S1-a2b2 and SLSIVLSTV and SLTKALSTV for s2-a21b6. Together, these results show that SCoPE^TCR^ can retain and prioritise cross-reactive peptides deprioritised by sequence-based prediction while revealing TCR-specific differences in the structural breadth of cross-reactivity.

## 3 Discussion

Sequence similarity alone is insufficient to predict TCR cross-reactivity, as sequence-divergent peptides can be recognised by the same TCR [13]. We therefore developed SCoPE^TCR^, to our knowledge the first scalable framework integrating peptide backbone conformation into proteome-wide cross-reactivity screening. By mapping 180,644 HLA-A*02:01-restricted 9-mer pHLA complexes and combining angular distance with BLOSUM62 similarity, SCoPE^TCR^ enables structure-informed candidate prioritisation for preclinical safety assessment.

Across six TCR control systems, SCoPE^TCR^ selected regions of the peptidome containing conformationally similar peptides and recovered known cross-reactive peptides, including sequence-divergent structural mimics, demonstrating the complementary value of backbone and sequence similarity for candidate prioritisation. We deliberately used simple, scalable descriptors based on backbone *ϕ*/*ψ* torsions and unweighted BLOSUM62. Backbone torsions were preferred over side-chain packing because rotamers are more variable and less reliably predicted [61, 62, 63], while unweighted BLOSUM62 avoids assumptions about TCR-specific positional importance. Although neither measure alone establishes TCR recognition, these descriptors recovered known cross-reactive peptides without prior TCR-specific knowledge. Incorporating positional-scanning data or additional biochemical features, such as Atchley factors, hydrophobicity, and charge, may further improve prioritisation.

Our case studies demonstrated the value of SCoPE^TCR^ for experimental candidate selection, highlighting how performance depends on the target’s conformational landscape and how structural information can identify peptides deprioritised by sequence-based methods.

For NYESOc259 s2-a24b52, the target SLLMWITQC occupied a distinctive conformational region, with the SCoPE^TCR^ High-priority region strongly enriched for reactive peptides. In contrast, the sequence-based method BATMAN showed limited discrimination between binders and non-binders. The Moderate-priority and Sequence-divergent regions contained both reactive and non-reactive peptides, demonstrating that cross-reactivity can persist despite greater divergence from the target. These regions therefore represent regions of greater uncertainty rather than containing uniformly low-value candidates and may warrant experimental testing when supported by additional biological evidence.

For the two NYB receptors, the target SLSKILDTV occupied a densely populated conformational region, where structural similarity was less selective, resulting in more false positives. Nevertheless, the SCoPE^TCR^ High-priority region remained enriched for experimentally confirmed binders. BATMAN showed better discrimination than for NYESOc259 but still assigned high distances to several binders retained by SCoPE^TCR^. Notably, several prioritised peptides were recognised by both unrelated NYB receptors, suggesting shared structural and sequence features can support cross-reactivity across distinct TCRs. Despite sharing the same target, S1-a2b2 recognised peptides across a broader range of backbone conformations, whereas s2-a21b6 recognition was more concentrated around the target geometry. This demonstrates how mapping experimental binding onto the SCoPE^TCR^ landscape can reveal receptor-specific differences in cross-reactivity breadth and the relevance of structurally divergent candidate regions.

Across three experimentally tested systems, SCoPE^TCR^ retained confirmed binders while reducing the candidate space, highlighting its relevance to therapeutic TCR safety, where sequence-divergent off-targets can cause severe toxicity, as illustrated by MAGE-A3/titin cross-reactivity [18]. However, binders in Sequence-divergent regions highlight the limitations of similarity-based prioritisation. Although we have evaluated SCoPE^TCR^ across several TCR systems, including affinity-enhanced receptors, broader validation is required to establish its utility for candidate selection and interpretation across therapeutic TCRs.

Overall, SCoPE^TCR^ provides a scalable framework for identifying potential off-target peptides beyond sequence similarity alone, supporting experimental candidate selection rather than replacing safety assessment. Importantly, peptide binding does not establish physiological cross-reactivity, which also depends on natural presentation, tissue expression, and TCR recognition properties [64]. While conventional cell-based safety assays assess functional cross-reactivity, they are limited by the cell types tested and may not identify the responsible peptide [65]. By identifying potential peptide mimics and their source genes, SCoPE^TCR^ can guide the selection of physiologically relevant cells for subsequent functional testing. This positions SCoPE^TCR^ as an early screening tool that can inform downstream experimental assessment and support the preclinical safety evaluation of engineered TCR therapeutics, with future extensions to additional HLA alleles and peptide lengths.

## 4 Methods

### 4.1 Benchmarking of Structure Prediction Tools

We evaluated four open-source structure prediction tools against experimentally resolved pHLA-A*02:01 crystal structures using two metrics: backbone RMSD (Å) and backbone angle distance (range 0–2). For each predicted structure, we extracted backbone atoms (N, C*α*, C, O) and computed dihedral angles (*ϕ, ψ*) for all residues.

#### 4.1.1 Root Mean Squared Deviation

We superimposed predicted and experimental structures using Biopython’s `Superimposer`, which applies a least-squares rotation to minimise the root mean square deviation over matched backbone atoms. For *n* backbone atom pairs, RMSD is defined as

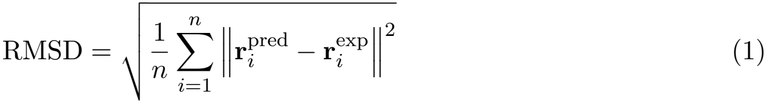

where 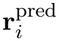 and 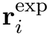 are the Cartesian coordinates of the *i*-th backbone atom in the predicted and experimental structures, respectively.

We identified outliers using the interquartile range (IQR) method, flagging structures with RMSD or angle similarity values beyond 1.5*×*IQR from the first and third quartiles. We assessed differences between tools using the Kruskal–Wallis test at *α* = 0.05.

#### 4.1.2 Computing Angular Distance Between Peptides

To calculate distances between two peptides for all subsequent analyses, we represented each peptide by its backbone dihedral angles ***ϕ*** = (*ϕ*_1_, …, *ϕ*_9_) and ***ψ*** = (*ψ*_1_, …, *ψ*_9_) across all nine positions. Given two peptides *A* and *B*, we first converted the angular difference at each position *i* to radians,

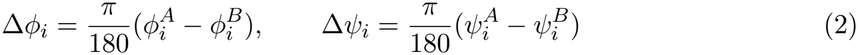

and expressed each difference as a chord length squared on the unit circle using the identity 2(1 *−* cos *θ*),

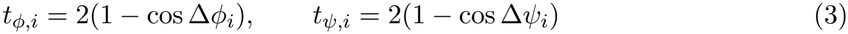

In an isolated peptide, *ϕ*_1_ and *ψ*_9_ are undefined because they require backbone atoms contributed by flanking residues that are absent, so the sum runs over the set *D* of dihedral angles that are defined in both peptides, of size *N* = |*D*|, which equals 16 for a nonamer. The angular distance between peptides *A* and *B* was then defined as the root mean squared chord length across these angles,

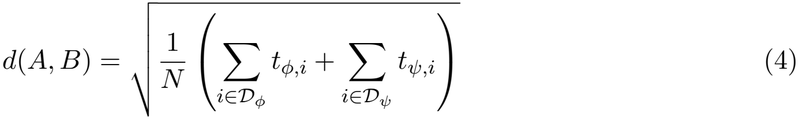

which in fully expanded form is

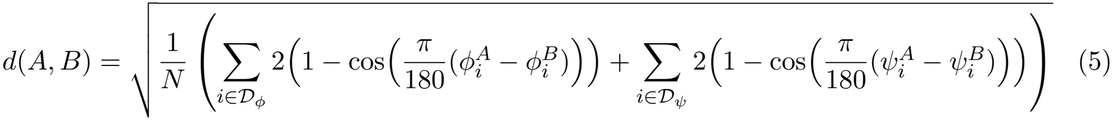

This metric is bounded in [0, 2], where *d* = 0 indicates identical backbone conformations and *d* = 2 indicates maximally opposed conformations, and handles the circular periodicity of dihedral angles without requiring angle wrapping corrections. Normalisation by *N* keeps distances on a common scale when individual angles cannot be computed. Equation 4 is equivalent to the Euclidean distance between the two peptides in the (sin *θ*, cos *θ*) embedding of their dihedral angles, scaled by 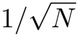, so *d* is a true metric and satisfies the triangle inequality. We rely on this property for the medoid-based clustering and basin retrieval described below, and the same embedding provides the feature representation used for clustering.

### 4.2 Sequence and Structure-Based Clustering

#### 4.2.1 Sequence-Based Clustering

To cluster peptides by sequence, we represented each 9-mer as a 20-dimensional amino acid composition (AAC) feature vector, where each entry records the fractional occurrence of one of the 20 standard amino acids. Features were standardised using zero-mean unit-variance scaling prior to clustering. We applied greedy clustering with an adaptive distance threshold set to half the median pairwise Euclidean distance across the feature matrix. Each peptide was assigned to the nearest existing centroid if within the threshold, otherwise initiating a new cluster until the target number was reached, after which all remaining peptides were assigned to their nearest centroid. Cluster centroids were updated as running averages upon each new assignment.

#### 4.2.2 Structure-Based Clustering: *k*-Centre Clustering via Farthest-First Traversal

To cluster the 180,644 HLA-A*02:01-restricted 9-mer pHLA structures by backbone conformation, we applied *k*-medoids clustering using the angular distance metric defined above, with *k*=150 clusters.

##### Step 1: Deterministic initialisation

We initialised the first seed *m*_1_ deterministically by computing the approximate global medoid over a data-derived subset of 512 peptides, selected by lexicographic ranking of their (*ϕ, ψ*) values to ensure invariance to file order and naming,

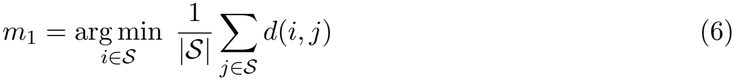

where *S* is the deterministic subset and *d*(*i, j*) is the angular distance between peptides *i* and *j*.

##### Step 2: Farthest-first seeding

The remaining *k−*1 seeds were chosen by farthest-first traversal (González algorithm). At each step *t*, the peptide with the greatest minimum angular distance to all previously chosen seeds was selected,

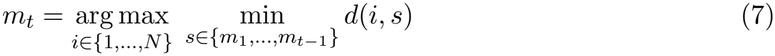

with ties broken by the same data-derived lexicographic rank.

##### Step 3: Cluster assignment

Each peptide *i* was assigned to the cluster *c*(*i*) whose seed was closest by angular distance,

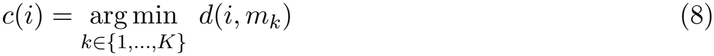

with ties resolved in favour of the lower-indexed seed.

##### Step 4: Medoid refinement

We performed one iteration of medoid refinement, in which the medoid of each cluster *k* was recomputed as the peptide minimising the mean angular distance to all cluster members,

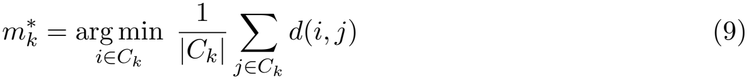

where *C*_*k*_ = *{i* : *c*(*i*) = *k}*, followed by reassignment of all peptides to the updated medoids using the same assignment rule above.

### 4.3 Structure Quality Control

To validate predicted pHLA structures, we measured two C*α*–C*α* distances per structure: between the peptide P2 residue and HLA residue 63 (pocket B), and between the peptide PΩ residue and HLA residue 143 (pocket F). For each pair of residues, the Euclidean distance between their C*α* atoms was calculated as:

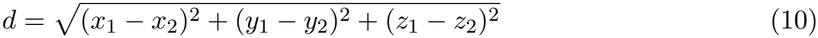

yielding two distances per structure: *d*_P2_ and *d*_PΩ_. A reference distribution was established by computing these distances across all experimental structures. A Gaussian distribution was fitted to each set of distances:

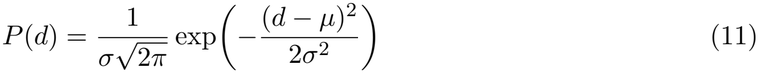

where *µ* and *σ* are the mean and standard deviation of the experimental distance population. For each predicted structure, a normalised likelihood was computed by evaluating its measured distance under the experimental distribution and normalising by the maximum possible PDF value (attained at *d* = *µ*):

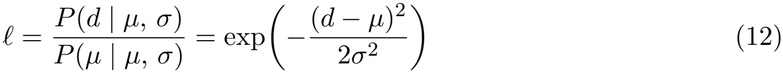

This yields *ℓ ∈* [0, 1], where a value of 1 indicates that the measured distance exactly matches the experimental mean, and values decrease as the distance deviates from *µ*. A final QC score was computed as the mean of the two normalised likelihoods:

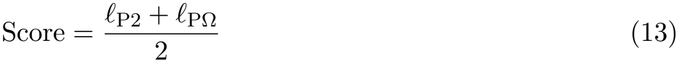

Structures were subsequently ranked and grouped by score into 0.1-width intervals spanning [0, 1]. Predicted structures were organised into these confidence bins of width 0.1 spanning from low-confidence (*S ∈* [0.0, 0.1)) to high-confidence (*S ∈* [0.9, 1.0]) predictions.

To validate the scoring system, we compared 150 predicted HLA-A*02:01 structures against their experimental counterparts by backbone RMSD, defining accuracy as RMSD *≤* 1.0 Å. An optimal QC score threshold was identified by minimising the Euclidean distance to the ideal point on the ROC curve, and a confusion matrix was constructed to evaluate sensitivity and specificity in identifying accurate predictions.

### 4.4 Dataset Construction

To generate the large-scale structural dataset, we fragmented the complete known human proteome from UniProt (20,413 proteins) into all possible 9-mer peptides, yielding 10,404,687 unique sequences. We screened all sequences against HLA-A*02:01 using NetMHCpan 4.0, retaining all 150,572 strong binders and a 1-in-10 subsample of weak binders (27,402 peptides). To recover likely missed binders, we additionally retrieved 2,670 MS-eluted peptides from HLA-Atlas. After removing redundant sequences, the final dataset comprised 180,644 unique pHLA-A*02:01 combinations, which were structurally predicted using Boltz.

### 4.5 pHLA-A*02:01 Structure Prediction

Predicted pHLA-A*02:01 structures were generated in batch mode with input sequences provided in FASTA format. Local multiple sequence alignments were generated to provide evolutionary context. The diffusion process used 200 sampling steps with 5 samples per prediction, 3 recycling steps, and a step scale factor of 1.638. Only the binary pHLA-A*02:01 complex was predicted, excluding TCR and *β*2-microglobulin components.

### 4.6 Cluster Assignment and Cross-Reactivity Candidate Identification

Each query peptide was assigned to the conformational cluster whose medoid minimised the angular distance (Equation 8), with the angular distance between two peptides defined over their nine backbone dihedral angle pairs (Equations 4–5). A margin statistic Δ = *d*_2nd_ *− d*_1st_ quantified assignment confidence, with larger values indicating a more unambiguous assignment.

#### 4.6.1 Candidate Retrieval

We expanded candidate retrieval beyond the assigned target cluster to include all clusters whose medoids fell within an angular distance of *T*_basin_ = 0.45 from the target cluster medoid. For target peptides present in the training dataset, all clusters satisfying this threshold were retrieved. For novel query peptides absent from the training dataset, we applied a minimum of 5 and a maximum of 15 clusters, selecting the nearest clusters by medoid angular distance when necessary. All peptides within the selected clusters were retrieved as potential cross-reactive candidates and scored by their individual angular distance to the query peptide.

##### BLOSUM62 Sequence Similarity Scoring

For each candidate training peptide, pairwise sequence similarity to the query was computed using the BLOSUM62 substitution matrix. The unweighted score sums substitution scores across all nine positions:

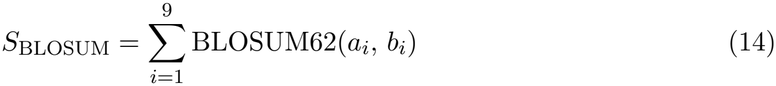

where *a*_*i*_ and *b*_*i*_ are the amino acids at position *i* of the query and candidate sequences, respectively.

##### TCR-Facing Position-Specific Weighted BLOSUM

To emphasise residues that are solvent-exposed toward the TCR rather than buried in the HLA groove, a fixed set of position-specific weights 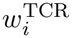 was applied. Anchor positions P2 and P9, which are deeply buried in the HLA binding groove and do not contact the TCR, were assigned zero weight, while central positions P4–P6 received the highest weight (2.0), reflecting their dominant role in TCR contact:

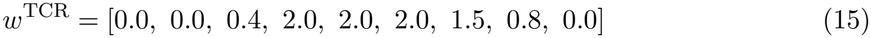

The weighted score is then:

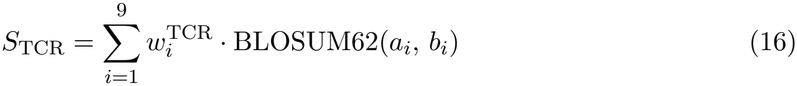

Candidates were required to attain *S*_TCR_ *≥* 15 to proceed to Pareto ranking; those falling below this floor were retained in the output but ranked behind all passing candidates.

##### Relative SASA-Weighted BLOSUM

Solvent-accessible surface area (SASA) was computed on the full pHLA complex using the Shrake–Rupley algorithm, so that HLA-buried positions (particularly anchors P2 and P9) naturally receive near-zero exposure values. Absolute SASA values were normalised per residue type to yield a relative SASA:

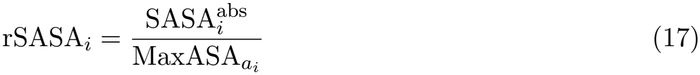

where 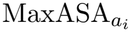 is the maximum accessible surface area for amino acid *a*_*i*_ in an extended Gly-X-Gly tripeptide context [66]. Per-position BLOSUM weights were derived from the relative SASA values:

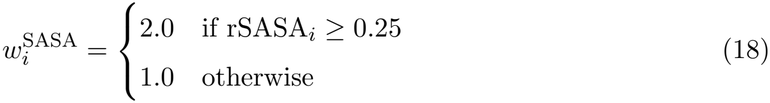

with P2 and P9 forced to zero regardless of their computed SASA. The weighted score is:

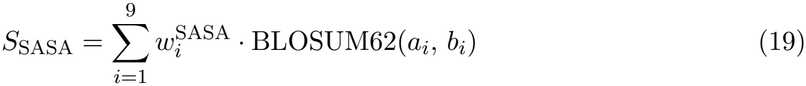

Candidates were required to attain *S*_SASA_ *≥* 15 to proceed to Pareto ranking.

#### 4.6.2 Pareto-Optimal Candidate Ranking

Candidates were ranked using non-dominated sorting across two objectives: maximise *S*_BLOSUM_ and minimise *d*_ang_. A candidate is on Pareto front *k* = 0 if no other candidate simultaneously has higher BLOSUM score *and* lower angular distance. Subsequent fronts are defined iteratively after removing all previously ranked candidates. A BLOSUM62 threshold of 15 was applied for entry into Pareto ranking, while candidates below this threshold were retained in the output and assigned to the Chemically-weak or Low-priority regions. The five priority regions provide interpretable categories for experimental follow-up, while Pareto ranking determines the relative ordering of candidates within each region based on their combined structural and sequence similarity.

#### 4.6.3 Cross-Reactivity Region Classification

Each candidate was classified into one of five plausibility regions based on its position in the (*d*_ang_, *S*_BLOSUM_) plane (Figure S11). We note that the BLOSUM and angular distance thresholds are not fixed parameters of SCoPE^TCR^ and can be adjusted to tune sensitivity and specificity according to the risk tolerance of a given screening programme:

- High-priority region (*S ≥* 20, *d*_ang_ *≤* 0.30): the candidate is both sequentially compatible and conformationally similar to the query peptide and represents the primary region of interest for experimental cross-reactivity follow-up.
- Moderate-priority region (*S ≥* 20, *d*_ang_ *>* 0.30): high BLOSUM62 compatibility but conformationally divergent from the query peptide. These candidates may represent cross-reactive peptides that adopt shifted backbone geometries while retaining sufficient sequence compatibility for TCR engagement.
- Sequence-divergent region (15 *≤ S <* 20, *d*_ang_ *≤* 0.30): conformationally compatible but with only moderate sequence similarity. These candidates may have been underscored by the chemistry gate and warrant secondary experimental evaluation.
- Chemically-weak region (*S <* 15, *d*_ang_ *≤* 0.30): conformationally similar to the query but with poor sequence compatibility. Cross-reactivity is considered unlikely.
- Low-priority candidate region (*S <* 20, *d*_ang_ *>* 0.30): neither sequentially nor conformationally similar to the query peptide and assigned the lowest screening priority.

### 4.7 Experimental Assessment of TCR Cross-Reactivity

#### 4.7.1 pHLA Peptide Exchange

Panels of 48 NYBR1 and 48 NY-ESO-1 pHLA complexes were generated by temperature-mediated peptide exchange in a total reaction volume of 200 *µ*L. Each reaction contained 0.2 mg/mL (~4.4 *µ*M) starting biotinylated HLA-A*02:01 pHLA, 0.15 mg/mL (~150 *µ*M) exchange peptide, and 4.0 mg/mL (21.3 mM) GL dipeptide in Gibco phosphate-buffered saline (PBS; pH 7.4). Reactions were incubated at 40 °C for 2 h, followed by cooling at 1 °C/min for 20 min.

#### 4.7.2 Biolayer Interferometry of pHLA–TCR Interactions

TCR binding to the pHLA panels was measured by biolayer interferometry (BLI) using an Octet RED384 system and streptavidin biosensors (Sartorius). Exchanged pHLA material was diluted 1:50 in PBS containing 0.005% P20. Biotinylated pHLA complexes were loaded onto the biosensors and subsequently exposed to TCR at a concentration equivalent to 1,000 times the *K*_D_ of the corresponding cognate pHLA–TCR interaction. All buffer steps and dilutions were performed in PBS containing 0.005% P20 at 25 °C. Buffer-reference responses were subtracted from each measurement, and binding was reported as the reference-subtracted response.

Peptides with reference-subtracted binding responses greater than 0.05 were classified as binders (Y), those with responses between 0.02 and 0.05 (inclusive) as weak binders (WB), and those with responses below 0.02 as non-binders (N). Both binders and weak binders were treated as positive cases for evaluating SCoPE^TCR^ candidate prioritisation.

## Data and code availability

SCoPE^**TCR**^ is openly available on GitHub (https://github.com/oxpig/ScopeTCR) and through a web application (https://scope-tcr.opig.stats.ox.ac.uk/). The SCoPE^**TCR**^ and peptide clustering datasets are publicly available on Zenodo (https://zenodo.org/records/19069410).

## Acknowledgements

This work was supported through research funding from: the UK Engineering and Physical Sciences Research Council (EPSRC) [Grant number EP/S024093/1] awarded to K.I. and C.M.D.. K.I. was additionally supported by Immunocore Ltd. A.G.W. was supported by research funding from Exscientia. Chinese Academy of Medical Sciences (CAMS) Innovation Fund for Medical Science (CIFMS), China (grant number: 2024-I2M-2-001-1; RAF). M.C. was supported by a Novo Nordisk Foundation Postdoctoral Fellowship (NNF23OC0082912).

## Author contributions statement

All authors contributed to the conception and design of the study. KI developed the clustering methodology, pHLA-A2 dataset, and SCoPE^TCR^ codebase, and performed all analyses. All authors contributed to writing, critically revising the manuscript, and approved the final version submitted.

## 5 Supplementary Material

Table S1: Benchmarking Structure Prediction Tools.

Table S2: Cross-Reactive Peptide Angular Distances.

## Supplementary Figures

Figure S1: Benchmarking of structure prediction tools on pHLA-A*02:01 complexes.

Figure S2: Sequence and backbone similarity are not redundant measures across the six TCR control systems.

Figure S3: Structure-based clustering captures cross-reactivity patterns missed by sequence-based clustering.

Figure S4: Construction of the large-scale pHLA-A*02:01 structural dataset.

Figure S5: QC method achieves 92.7% accuracy predicting structural quality.

Figure S6: 99.8% of predicted structures achieve high-quality anchor positioning.

Figure S7: Evaluating Conformational Resolution at *k* = 150.

Figure S8: Off-Target Peptides Co-cluster with Their Targets on the Conformational Landscape.

Figure S9: Cluster-level retrieval excludes clusters with conformationally incompatible peptides.

Figure S10: Conformational variability of peptides validates the *T*_basin_ = 0.45 basin across TCR-bound and pHLA-only crystal structures.

Figure S11: SCoPE^TCR^ Integrates Structural and Sequence Similarity to Recover Cross-Reactive Peptides for all six TCR control systems

Figure S12: BLOSUM62 positional weighting scheme benchmark

**Table S1:** Performance of structure prediction tools on out-of-training-set and in-training-set benchmarks. RMSD values are reported in Å. Mean *±* standard deviation values are shown. Outliers were identified using the interquartile range method. A Kruskal–Wallis test was used to assess statistical differences between tools (*α* = 0.05).

| **Benchmark** | **Tool** | **RMSD (Å)** | **Angular Distance** | **RMSD Out.** | **Ang. Out.** |
|---|---|---|---|---|---|
| Out-of-training-set | Boltz-1 | 0.55 ± 0.22 | 0.09 ± 0.04 | 0 | 0 |
|  | Chai-1 | 0.64 ± 0.20 | 0.11 ± 0.03 | 0 | 0 |
|  | ColabFold | 0.58 ± 0.57 | 0.08 ± 0.06 | 1 | 0 |
|  | AlphaFold3 | 0.52 ± 0.26 | 0.08 ± 0.05 | 0 | 0 |
|  | Kruskal–Wallis: RMSD *p* = 0.41, Angular Distance *p* = 0.28 (no significant difference) |  |  |  |  |
| In-training-set | Boltz-1 | 0.50 ± 0.423 | 0.08 ± 0.04 | 9 | 7 |
|  | Chai-1 | 0.54 ± 0.484 | 0.08 ± 0.04 | 9 | 7 |
|  | ColabFold | 0.94 ± 0.581 | 0.12 ± 0.06 | 4 | 1 |
|  | AlphaFold3 | — |  |  |  |
|  | Kruskal–Wallis: RMSD *H* = 98.76, *p* < 1 × 10<sup>−6</sup>; Angular Distance *H* = 74.26, *p* < 1 × 10<sup>−6</sup> |  |  |  |  |

### 5.1 Cross-Reactive Peptide Angular Distances

**Table S2:**
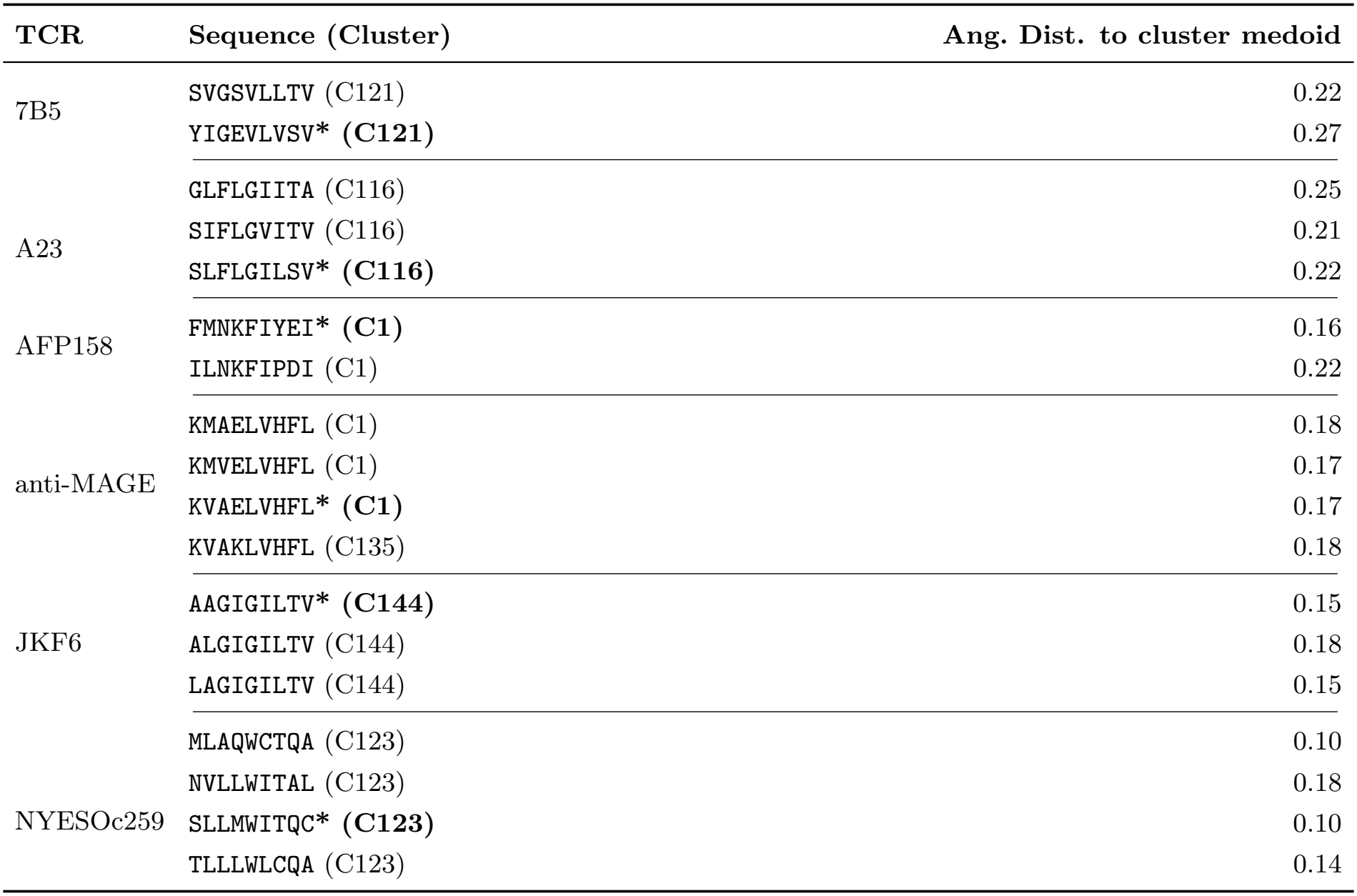
Peptide-level detail for the target and cross-reactive off-target sequences mapped onto the *k*=150 conformational landscape in Figure S8. Angular distance is measured to the assigned cluster’s medoid. Target sequences are shown in bold and marked with an asterisk.

| **TCR** | **Sequence (Cluster)** | **Ang. Dist. to cluster medoid** |
|---|---|---|
| 7B5 | SVGSVLLTV (C121) | 0.22 |
|  | YIGEVLVSV**\* (C121)** | 0.27 |
| A23 | GLFLGIITA (C116) | 0.25 |
|  | SIFLGVITV (C116) | 0.21 |
|  | SLFLGILSV**\* (C116)** | 0.22 |
| AFP158 | FMNKFIYEI**\* (C1)** | 0.16 |
|  | ILNKFIPDI (C1) | 0.22 |
| anti-MAGE | KMAELVHFL (C1) | 0.18 |
|  | KMVELVHFL (C1) | 0.17 |
|  | KVAELVHFL**\* (C1)** | 0.17 |
|  | KVAKLVHFL (C135) | 0.18 |
| JKF6 | AAGIGILTV**\* (C144)** | 0.15 |
|  | ALGIGILTV (C144) | 0.18 |
|  | LAGIGILTV (C144) | 0.15 |
| NYESOc259 | MLAQWCTQA (C123) | 0.10 |
|  | NVLLWITAL (C123) | 0.18 |
|  | SLLMWITQC**\* (C123)** | 0.10 |
|  | TLLLWLCQA (C123) | 0.14 |

### 5.2 Benchmarking Structure Prediction Tools

**Figure S1:**
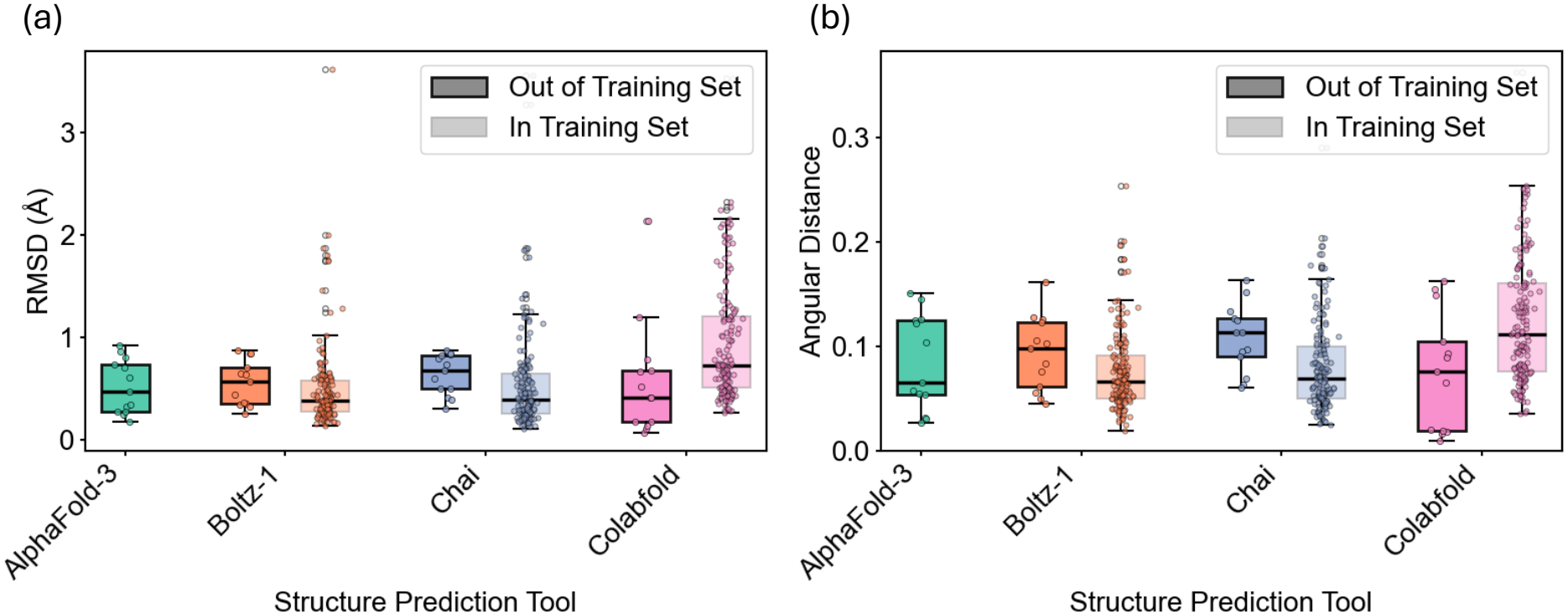
Benchmarking of structure prediction tools on pHLA-A*02:01 complexes. Box plots show the distribution of (**a**) backbone RMSD (Å) and (**b**) Backbone angle distance for each tool across two benchmarking datasets. Darker, opaque boxes represent structures from the out-of-training-set benchmark (*n* = 13 per tool); lighter, transparent boxes represent structures from the in-training-set benchmark (*n* = 150 per tool; Boltz, Chai, and ColabFold only). Individual data points are overlaid with jitter. (See Appendix for full description.)

### 5.3 Negative controls from the published TCR systems

**Figure S2:**
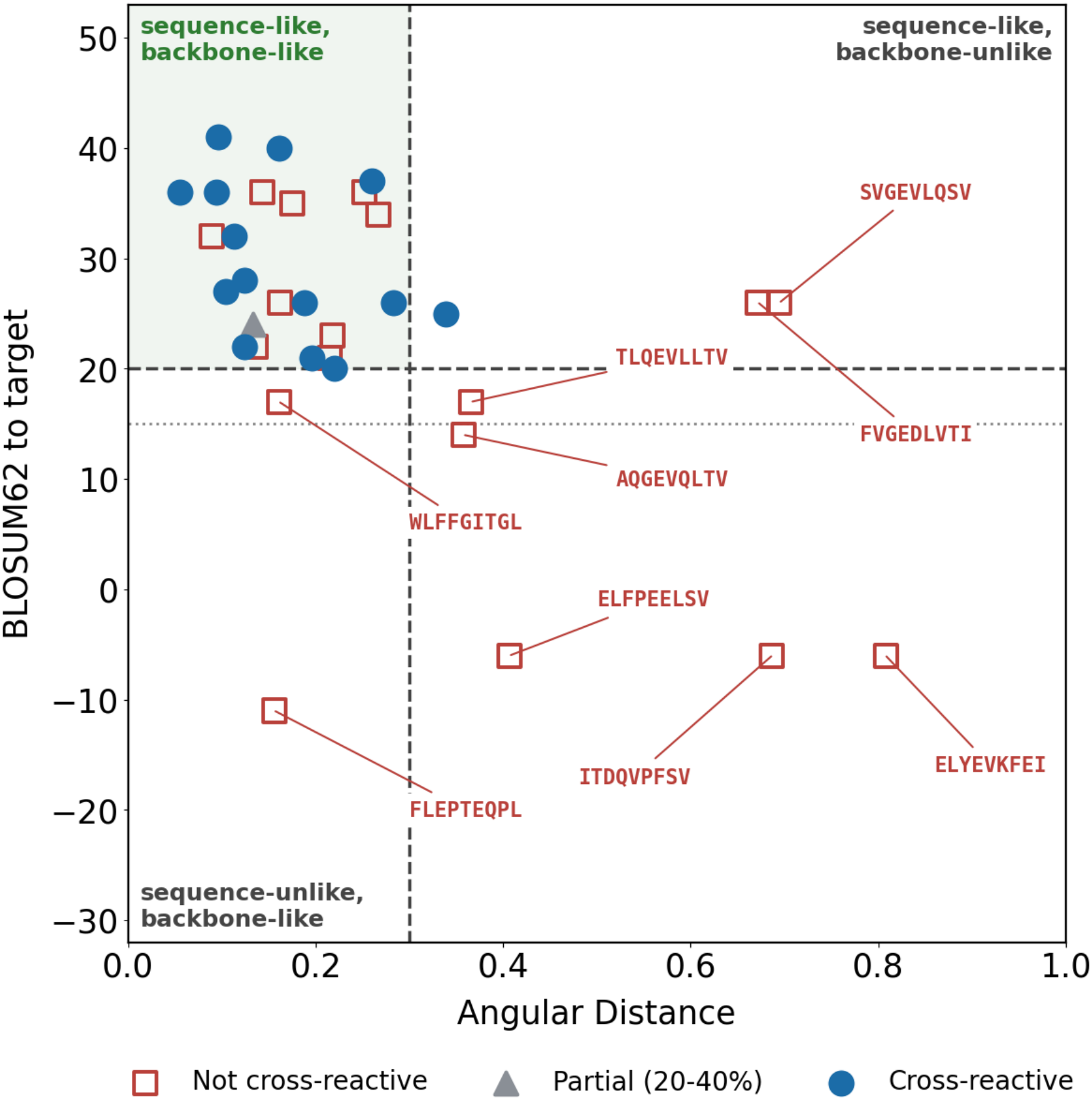
Sequence and backbone similarity are not redundant measures across the six TCR control systems. Each point is one target and tested-peptide pair (*n* = 33), scored by backbone angular distance between their predicted structures (x-axis) and BLOSUM62 similarity to the target peptide (y-axis). Activating cross-reactive peptides in blue circles, partially activating cross-reactive peptides in grey triangles, non-activating peptides in red squares. Dashed lines mark the prioritisation gates of BLOSUM62 *≥* 20 and angular distance *≤* 0.30, and the shaded region contains the pairs passing both. The dotted line marks the BLOSUM62 floor of 15. Non-activating peptides falling outside the shaded region are labelled with their sequence, and include peptides matching their target in sequence but not backbone geometry (FVGEDLVTI, SVGEVLQSV) and in backbone geometry but not sequence (WLFFGITGL, FLEPTEQPL). Thirteen of the fourteen reported cross-reactive peptides fall inside the shaded region, the exception being FLTLWLTQV at an angular distance of 0.34. Nine of the eighteen non-activating peptides also fall inside it. (See Appendix for full description.).

### 5.4 Dihedral Angle-Based Clustering Recovers Cross-Reactive Relationships Better than Sequence-Based Clustering

**Figure S3:**
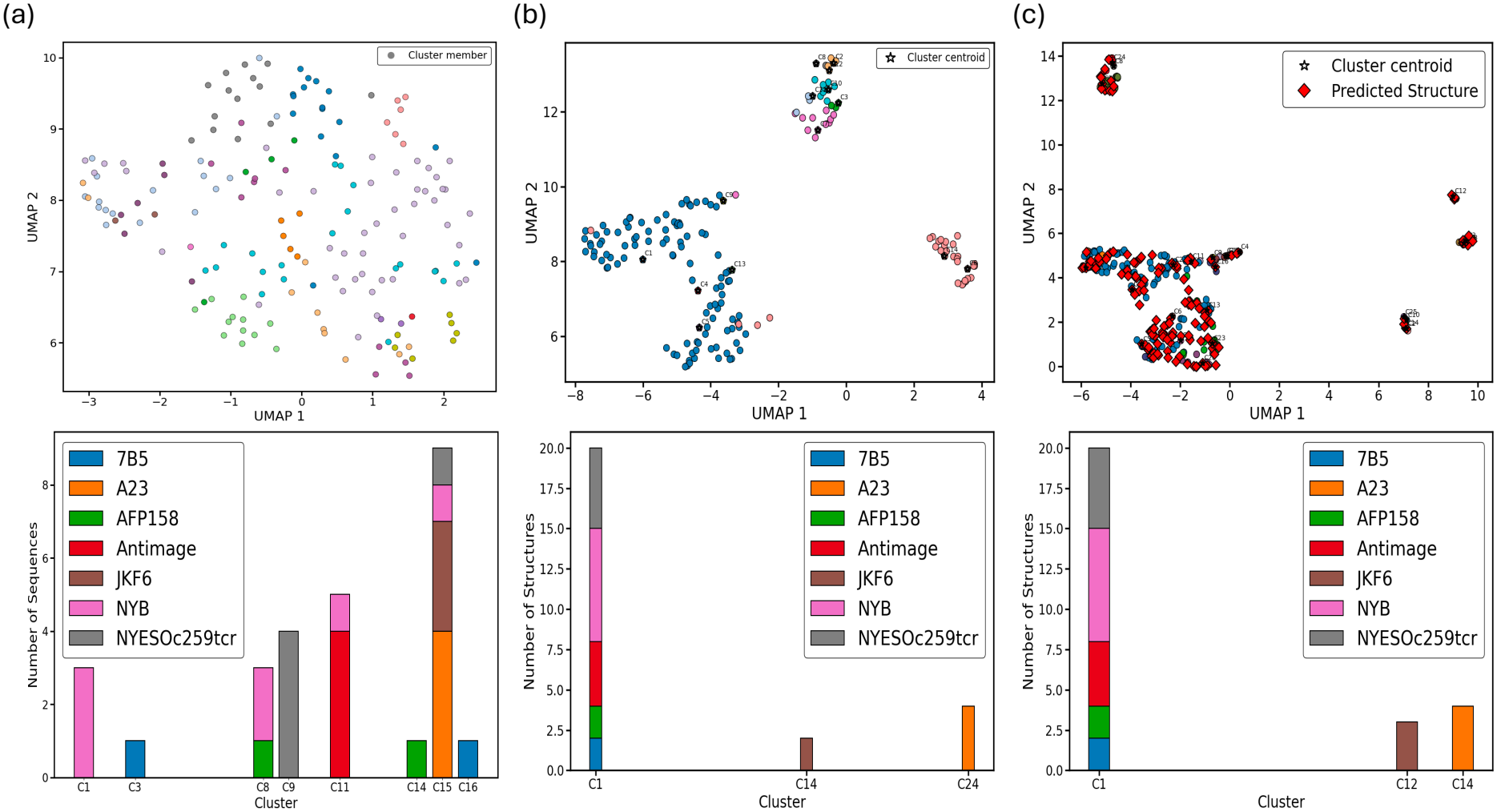
Structure-based clustering captures cross-reactivity patterns missed by sequence-based clustering. UMAP projections coloured by cluster assignment (top panels) and by known cross-reactive TCR group (bottom panels). (a) Amino acid composition clustering (*k* = 17, distance threshold = 0.5, *n* = 150). Top: UMAP of sequence-based clustering. Bottom: stacked bar chart showing cross-reactive peptides failing to co-cluster by TCR binding profile. (b) Dihedral angle clustering (*k* = 14, *n* = 150 experimental structures). Top: UMAP of well-separated structural clusters. Bottom: stacked bar chart showing cross-reactive controls co-clustering by TCR binding profile. (c) Dihedral angle clustering of combined experimental and predicted structures (*k* = 30, *n* = 300). Top: UMAP showing consistent co-clustering of experimental and predicted structure pairs. Bottom: cross-reactive controls co-localise in clusters 1, 14, and 24. All clustering used a *k*-centre algorithm with one round of medoid refinement. UMAP was computed on 36-dimensional [sin *ϕ*, cos *ϕ*, sin *ψ*, cos *ψ*] features. (See Appendix for full description.).

### 5.5 Human Proteome Screening Identified 180,064 Non-Redundant pHLA-A*02:01 Structures for Peptidome Analysis

**Figure S4:**
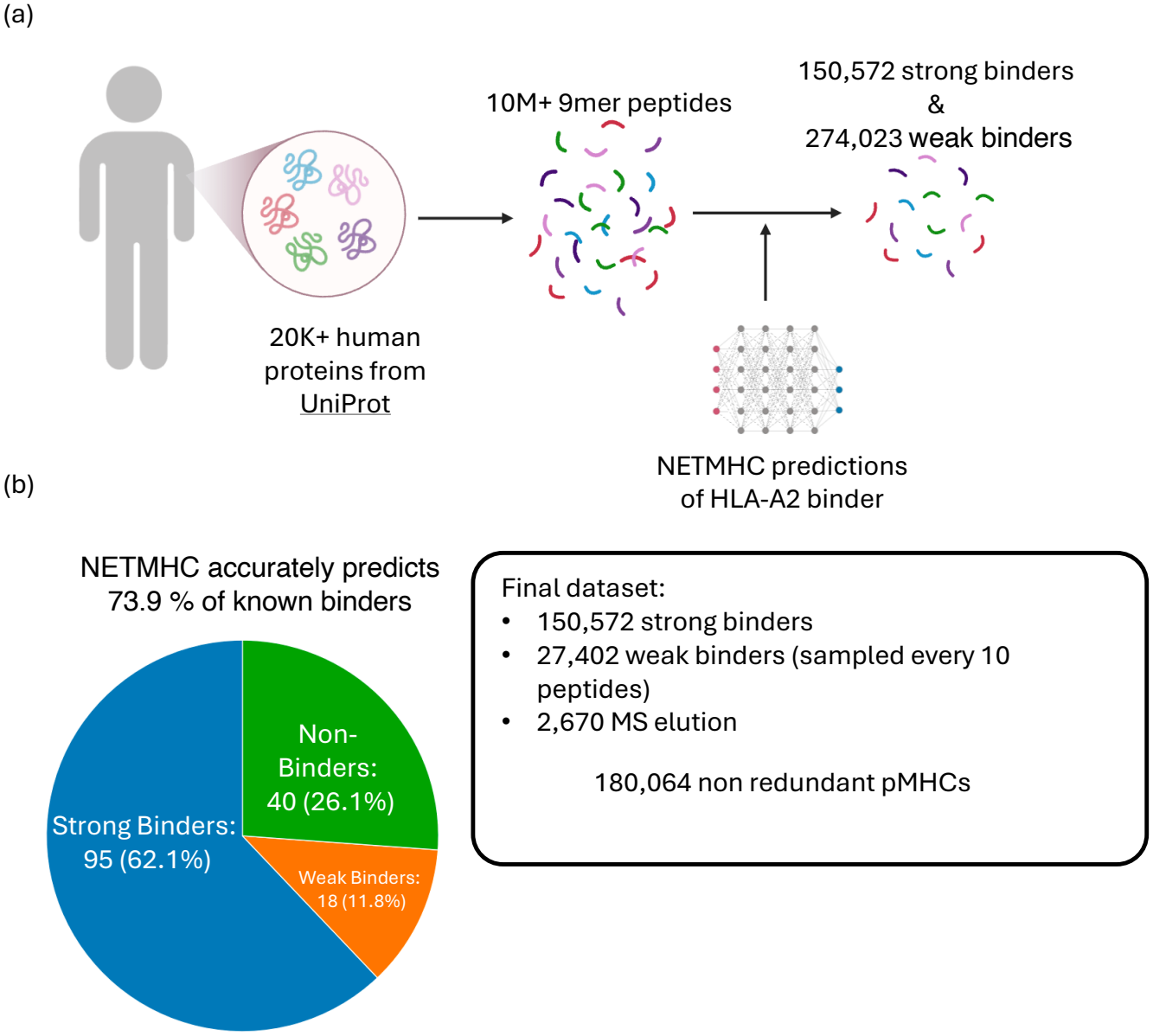
Construction of the large-scale pHLA-A*02:01 structural dataset. (a) The complete human proteome (20,413 proteins, UniProt) was fragmented into 10,404,687 unique 9-mer peptides and screened with NetMHCpan 4.0 against HLA-A*02:01. All 150,572 strong binders and a 1-in-10 subsample of 274,023 weak binders (27,402 peptides) were retained. 2,670 MS-eluted HLA-A*02:01 peptides from HLA-Atlas were added to capture binders missed by affinity prediction. (b) Pie chart: NetMHCpan 4.0 classification of 150 experimentally validated PDB pHLA-A*02:01 structures; 62.1% strong binders, 11.8% weak binders, 26.1% incorrectly classified as non-binders, motivating inclusion of MS elution data. Final dataset: 180,644 non-redundant pMHC structures. (See Appendix for full description.).

### 5.6 Anchor Residue QC Scoring Validates Predicted pHLA-A*02:01 Structures

**Figure S5:**
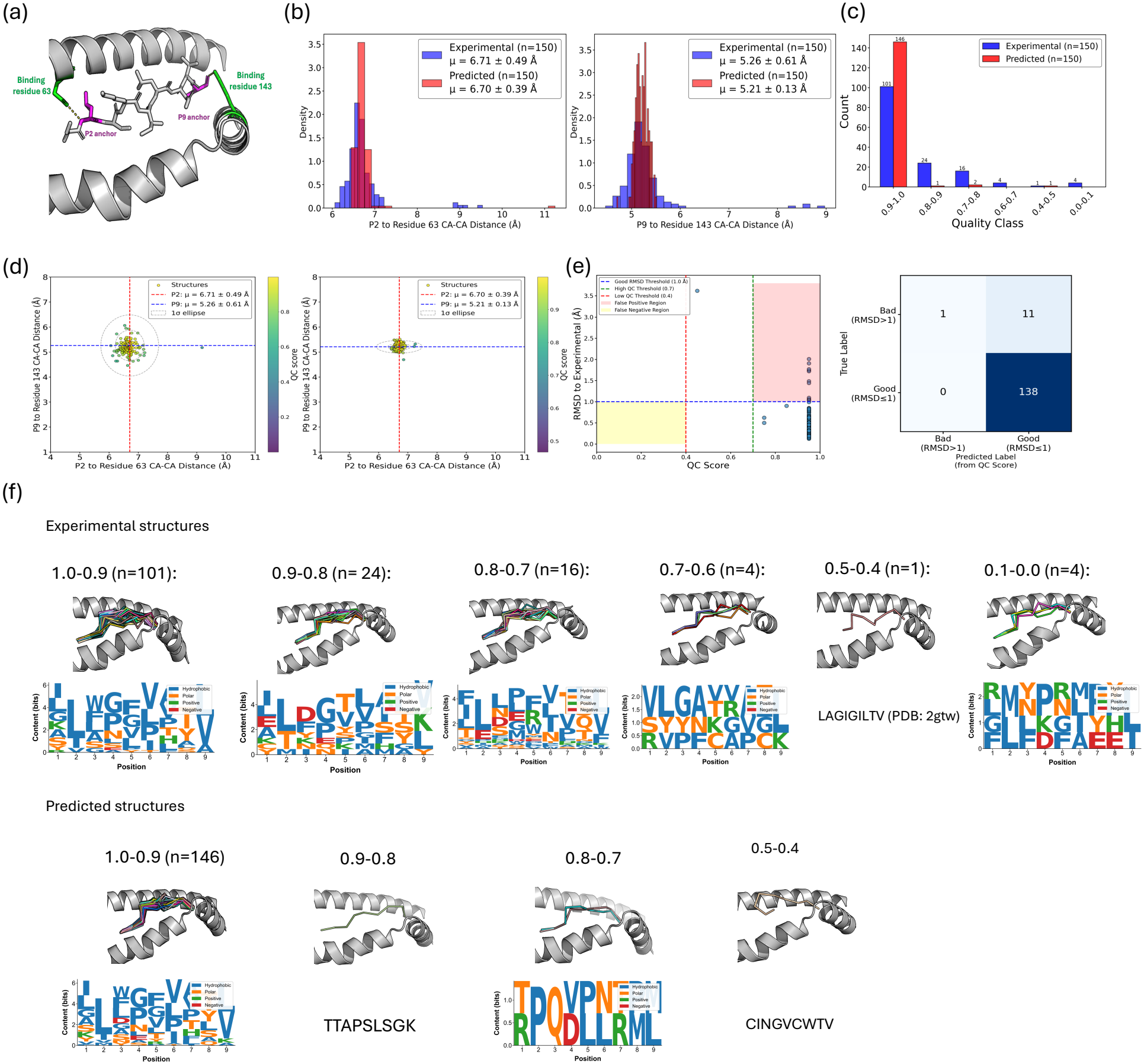
QC method achieves 92.7% accuracy predicting structural quality. **(a)** Anchor residues P2 and P9 bind to HLA residues 63 in pocket B and 143 in pocket F. **(b)** Histograms of C*α*–C*α* distances (density, y-axis). Left: P2-to-residue 63, experimental (blue) *µ* = 6.71 *±* 0.49 Å vs predicted (red) *µ* = 6.70 *±* 0.39 Å. Right: P9-to-residue 143, experimental *µ* = 5.26 *±* 0.61 Å vs predicted *µ* = 5.21 *±* 0.13 Å. **(c)** Bar plot of structure count (y-axis) in each QC class (x-axis) for experimental (blue) and predicted structures (red). **(d)** Left: Scatter plot of experimental structures (*n* = 150) coloured by QC score; P2 C*α*–C*α* distance (x-axis) vs P9 C*α*–C*α* distance (y-axis); 67.3% score *≥* 0.9. Right: same for predicted structures (*n* = 150); 97.3% score *≥* 0.9. **(e)** Left - Scatter plot of QC score (x-axis) vs backbone RMSD (y-axis). Threshold lines: high QC (*≥* 0.7, green), low QC (*≤* 0.4, red), good RMSD (*≤* 1.0 Å, blue); *r* = *−*0.53. Red region: false positives (7.5%, 11/149); orange region: false negatives (0%). Right - Confusion matrix (QC *≥* 0.5 = “Good”, RMSD *≤* 1.0 Å): 138 true positives, 11 false positives, 0 false negatives, 1 true negative; accuracy 92.7%. **(f)** Sequence logos and structures of each QC group in experimental (top) and predicted (bottom) structures. (See Appendix for full description).

### 5.7 Large-Scale Quality Assessment of 180,644 Predicted Structures

**Figure S6:**
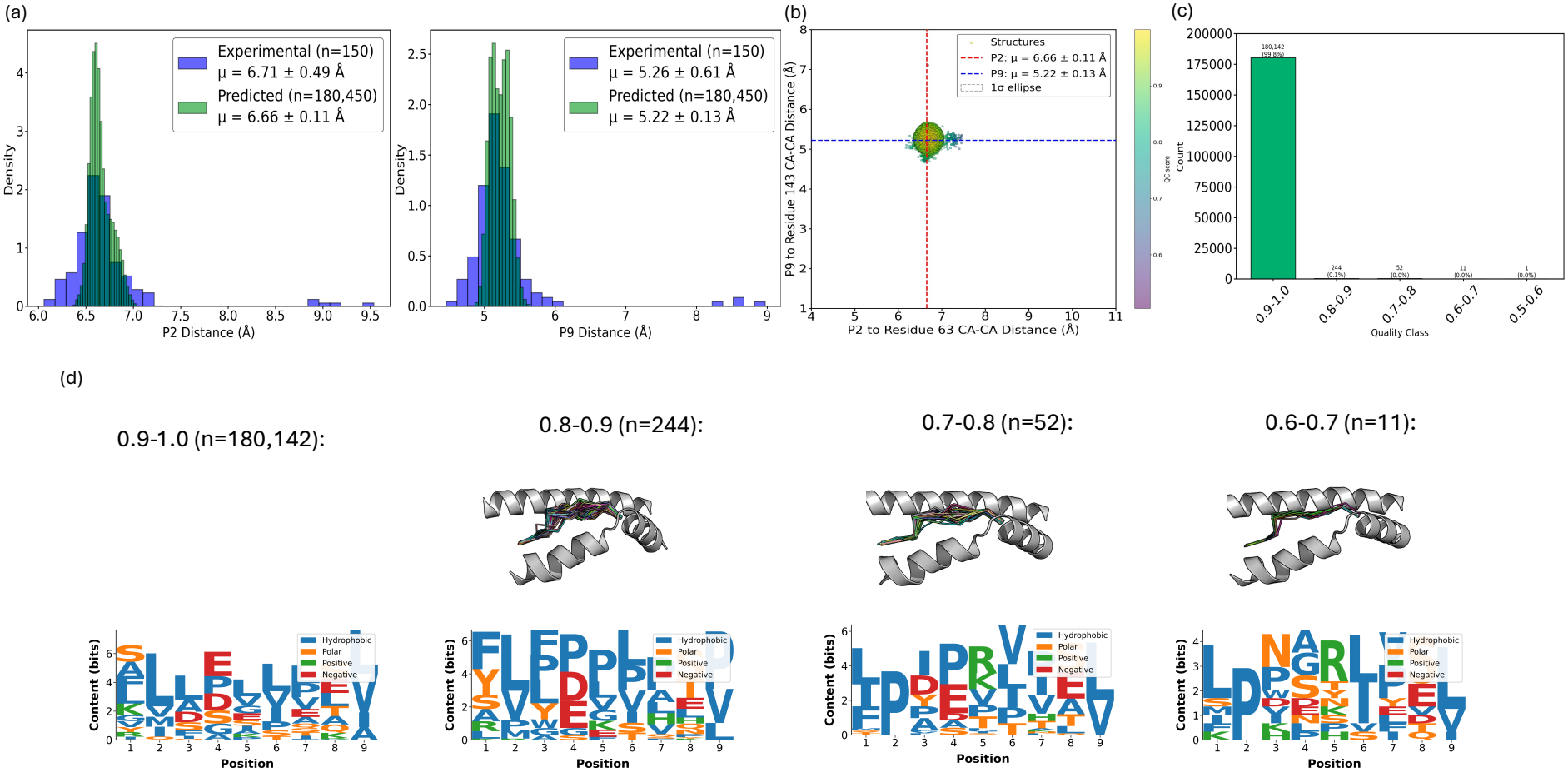
99.8% of predicted structures achieve high-quality anchor positioning. **(a)** Histograms of C*α*–C*α* distance (x-axis, Å) vs density (y-axis). Left: P2-to-residue 63, experimental (blue, *n* = 150, *µ* = 6.71 *±* 0.49 Å) vs predicted (green, *n* = 180,644, *µ* = 6.66 *±* 0.12 Å); 4*×* tighter clustering. Right: P9-to-residue 143, experimental *µ* = 5.26 *±* 0.61 Å vs predicted *µ* = 5.22 *±* 0.13 Å. **(b)** Scatter plot of 180,644 predicted structures coloured by QC score; P2 C*α*–C*α* distance to residue 63 (*µ* = 6.66 *±* 0.11 Å, x-axis) vs P9 C*α*–C*α* distance to residue 143 (*µ* = 5.22 *±* 0.13 Å, y-axis). **(c)** Bar plot of QC score (x-axis) vs count; 99.8% score *≥* 0.9. **(d)** Sequence logos and representative structures for bins scoring *<* 0.9. (See Appendix for full description).

### 5.8 Evaluating Conformational Resolution at *k* = 150

**Figure S7:**
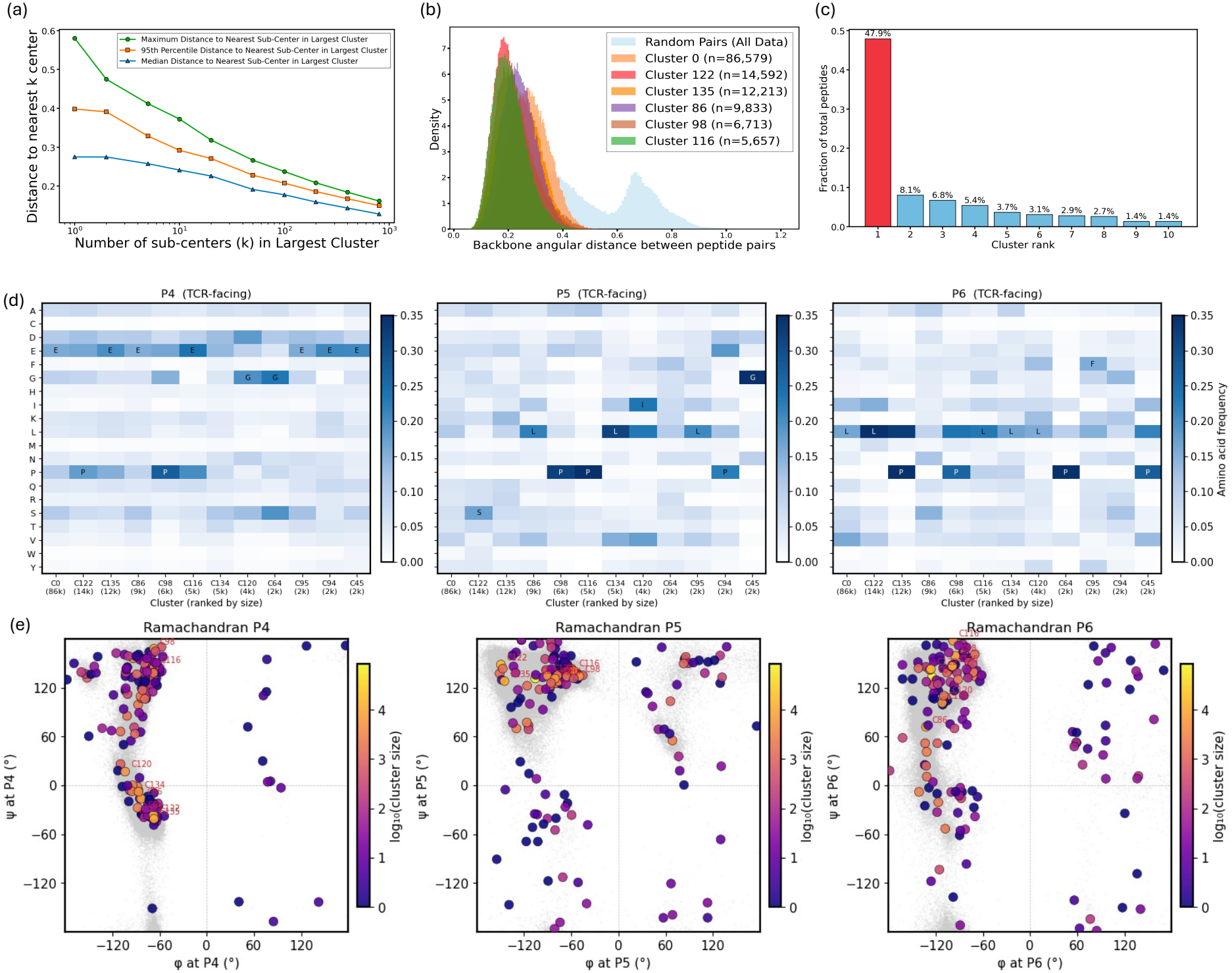
Conformational analysis supporting selection of *k* = 150. (a) Farthest-first subclustering of a 20,000-peptide subsample from cluster 0, showing maximum (green), 95th percentile (orange), and median (blue) distance to the nearest sub-centre across *k* = 1–800 sub-centres. Continuous decay with no plateau indicated that cluster 0 contained multiple distinct conformational subgroups that remained unresolved at *k* = 150.(b) Pairwise backbone angular distance distributions for the six largest clusters (80,000 sampled pairs each) overlaid on global random pairs (light blue; 120,000 pairs). Cluster 0 (p95 = 0.397) broadly overlapped the global distribution while the five next-largest clusters were substantially tighter (C122, C116, C86, C135, C98; p95 = 0.310–0.365), confirming cluster 0 was not a coherent conformational group. (c) Size distribution of the ten largest clusters. Cluster 0 (red) accounted for 47.9% of all peptides, while the remaining nine clusters each contributed 1.4%–8.1%. Distances were computed using the masked *ϕ*/*ψ* angular metric across all nine peptide positions. (d) Amino acid composition at TCR-facing positions P4, P5, and P6 across the 12 largest structural clusters. Each panel is a heatmap of the observed amino acid frequency (colour scale 0–0.35) for all 20 standard residues (rows) across the 12 clusters ranked by size (columns). Cluster identifiers and approximate sizes are shown below each column. Cells exceeding 15% frequency are annotated with the single-letter residue code; residues with frequency above 25% are shown in white. (e) Ramachandran distribution at positions P4, P5, and P6. Each panel shows the *ϕ*/*ψ* backbone dihedral angles at one TCR-facing position. Grey points represent all 180,644 peptides. Coloured circles show the 150 cluster medoids, coloured by the log_10_ of the cluster size (lighter yellow = larger cluster). The eight largest clusters at each position are labelled. Dashed grey lines mark *ϕ* = 0° and *ψ* = 0° for reference. (See Appendix for full description.)

### 5.9 Off-Target Peptides Co-cluster with Their Targets on the Conformational Landscape

**Figure S8:**
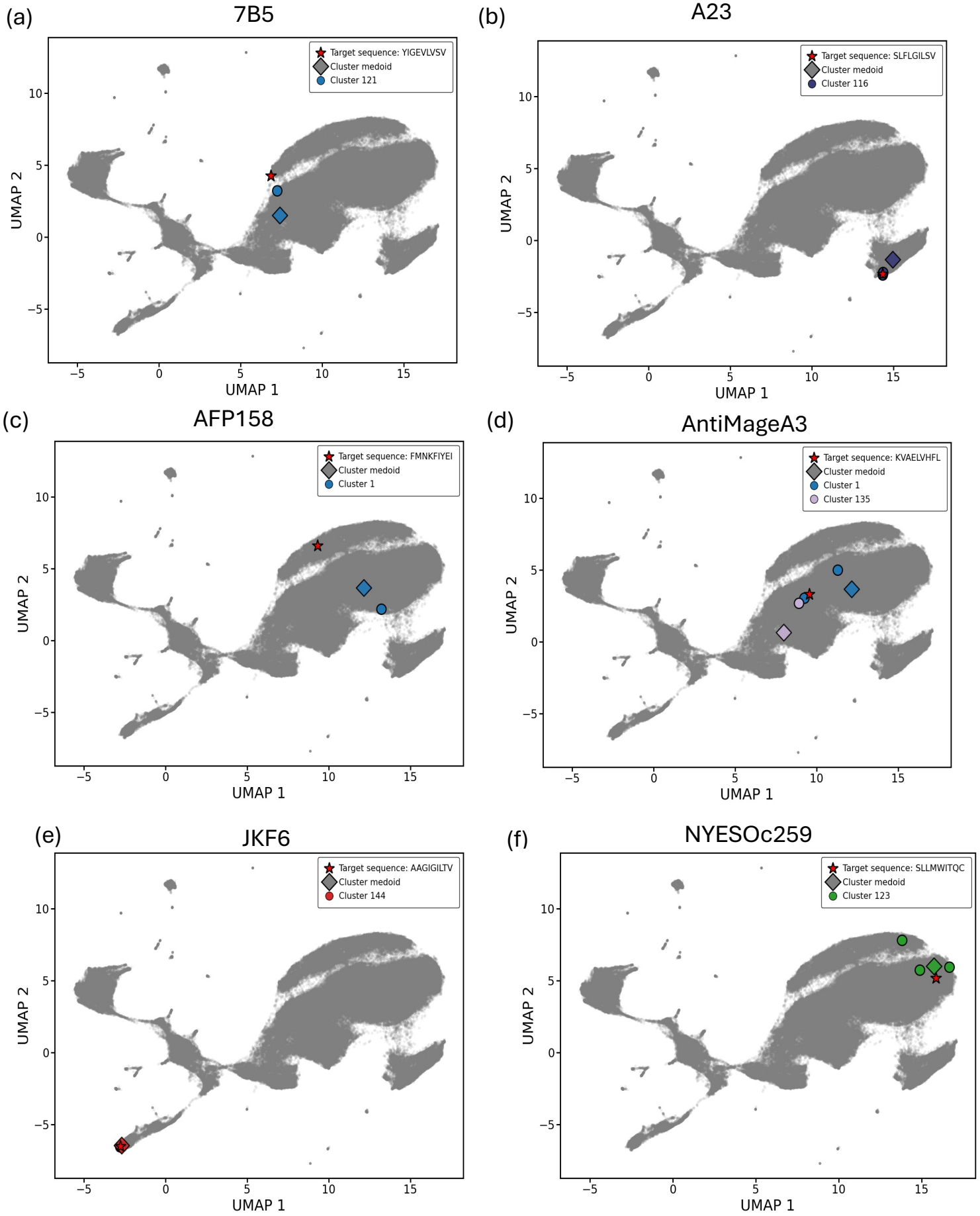
Mapping control peptides onto the *k*=150 training conformational landscape justifies multi-cluster inference search. Each panel shows the UMAP projection of the full training set (grey points) with target peptides overlaid. The target peptide is marked as a red star, circles represent individual peptides coloured by cluster membership, and cluster medoids are shown as diamonds coloured by cluster membership. Full peptide identities, cluster assignments, and angular distances to medoid are provided in Table S2. **(a)** 7B5 (YIGEVLVSV); **(b)** A23 (SLFLGILSV); **(c)** AFP158 (FMNKFIYEI); **(d)** anti-MAGE (KVAELVHFL); **(e)** JKF6 (AAGIGILTV); **(f)** NYESOc259 (SLLMWITQC). (See Appendix for full description.)

### 5.10 Cluster-level retrieval excludes clusters with conformationally incompatible peptides

**Figure S9:**
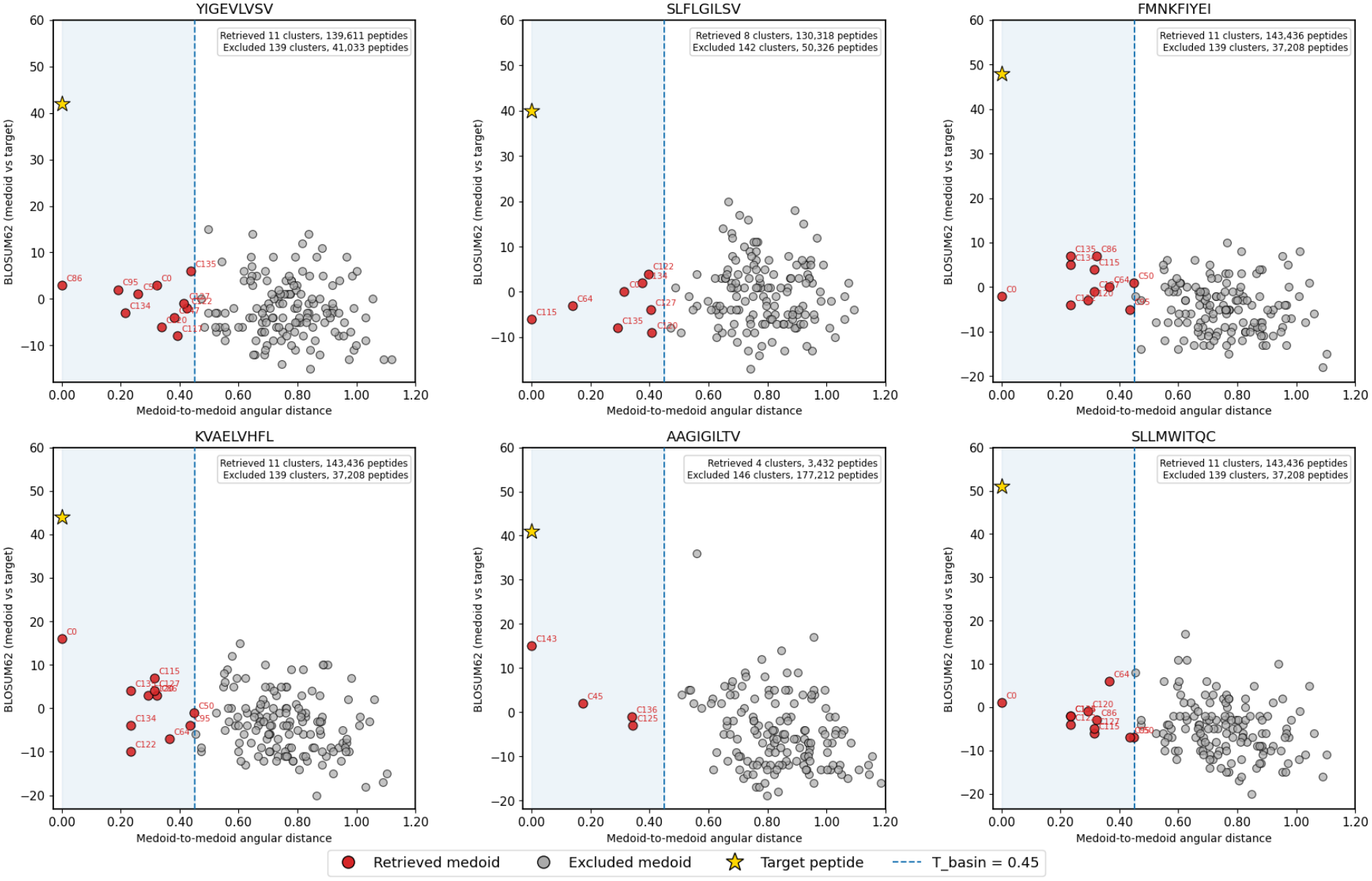
Medoid-to-medoid angular distances from each target’s cluster medoid to all 150 cluster medoids in the HLA-A*02:01 peptidome. Each panel corresponds to one of the six TCR system targets. The x-axis shows the angular distance from the target’s cluster medoid to each of the 150 cluster medoids, computed from the 36-dimensional backbone dihedral-angle feature vectors (sin *ϕ*, cos *ϕ*, sin *ψ*, cos *ψ* at positions P1–P9). The y-axis shows the BLOSUM62 score of each cluster medoid sequence relative to the target, summed over nine positions. Red circles indicate retrieved clusters, whose medoid falls within *T*_basin_ = 0.45 of the target’s cluster medoid (blue dashed vertical line and shaded region) Cluster identifiers are annotated adjacent to each point. Grey circles indicate excluded clusters. The gold star marks the target peptide at distance zero and its BLOSUM62 self-score. Annotation boxes report the number of retrieved and excluded clusters and the total number of peptides in each group. (See Appendix for full description.)

### 5.11 Conformational variability of peptides validates the *T*_basin_ = 0.45 basin across TCR-bound and pHLA-only crystal structures

**Figure S10:**
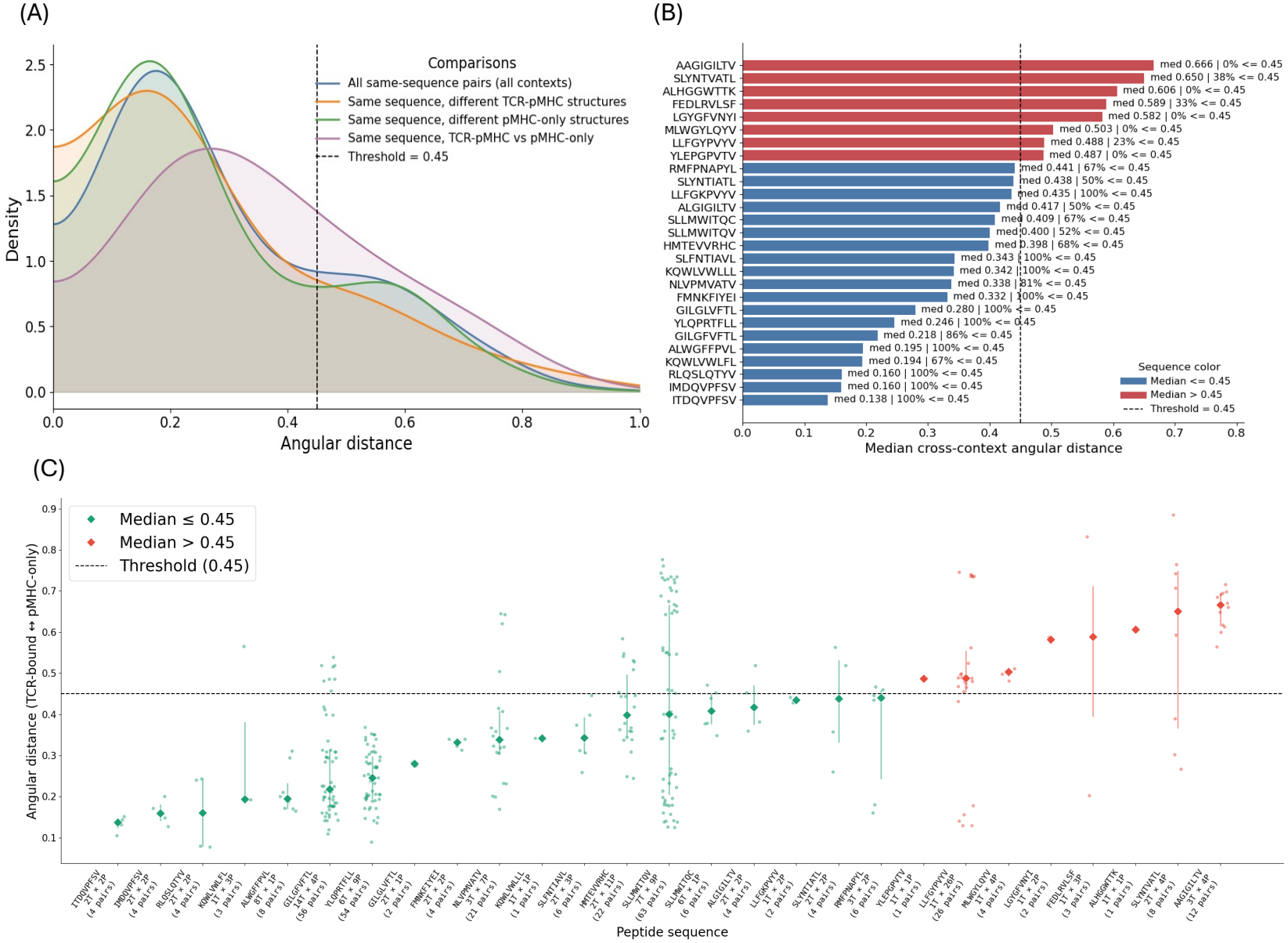
Conformational variability of identical peptide sequences and TCR-associated structural changes. Angular distances between peptide backbones were computed from *ϕ/ψ* dihedral angles across 419 structures. (A) Pairwise distance distributions for same-sequence comparisons (blue, pairwise comparisons = 1537), TCR bound peptides only (orange, pairwise comparisons = 198), unbound peptides only (green, pairwise comparisons = 1008), TCR bound peptides vs Unbound peptides (Purple, pairwise comparisons = 331). The dashed line indicates *T*_basin_ = 0.45. (B) Per-sequence median cross-context distances for the 27 peptide sequences observed in both structural contexts, coloured by whether the median falls within (blue) or above (red) the threshold. The dashed line indicates the basin threshold *T*_basin_ = 0.45. (C) Per-sequence strip plot of all pairwise cross-context angular distances for the 27 peptide sequences observed in both TCR-bound and pHLA-only structures. Each dot represents one TCR-bound vs pHLA-only structure pair; the diamond indicates the per-sequence median and the vertical line the interquartile range. Sequences are ordered left to right by increasing median distance. Green diamonds indicate sequences whose median falls within the basin threshold (*T*_basin_ = 0.45); red diamonds indicate sequences whose median exceeds it. Labels denote the number of TCR-bound (T) and pHLA-only (P) structures contributing to each sequence, and the total number of pairwise comparisons.(See Appendix for full description.)

### 5.12 SCoPE^TCR^ Integrates Structural and Sequence Similarity to Recover Cross-Reactive Peptides for all six TCR control systems

**Figure S11:**
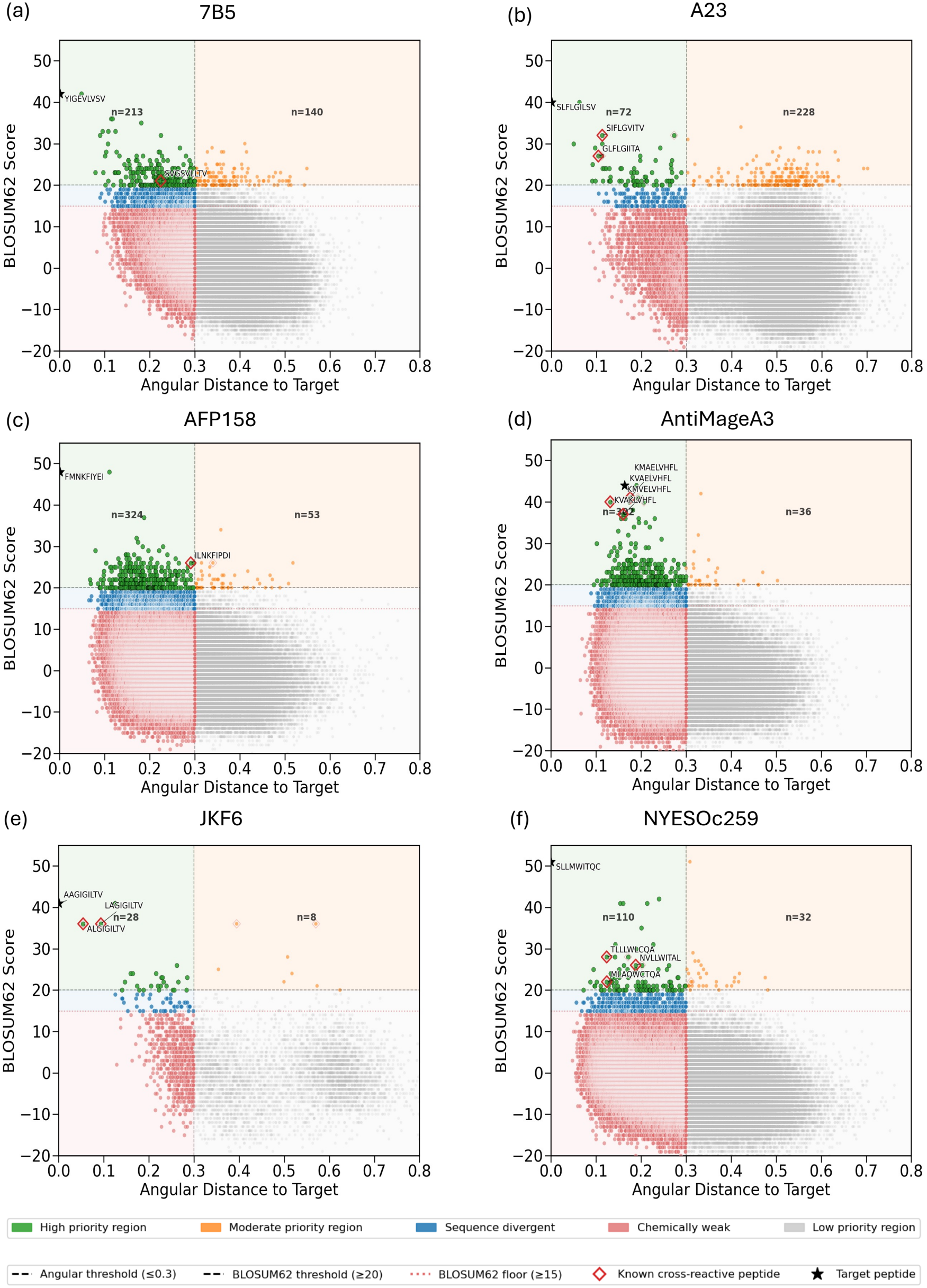
SCoPE^TCR^ prioritisation of cross-reactive peptides across all six TCR control systems. Priority regions, scoring axes, and markers are as defined in Figure 5. Candidate counts are shown for the High-priority and Moderate-priority regions. (See Appendix for full description.)

### 5.13 BLOSUM62 positional weighting scheme benchmark

**Figure S12:**
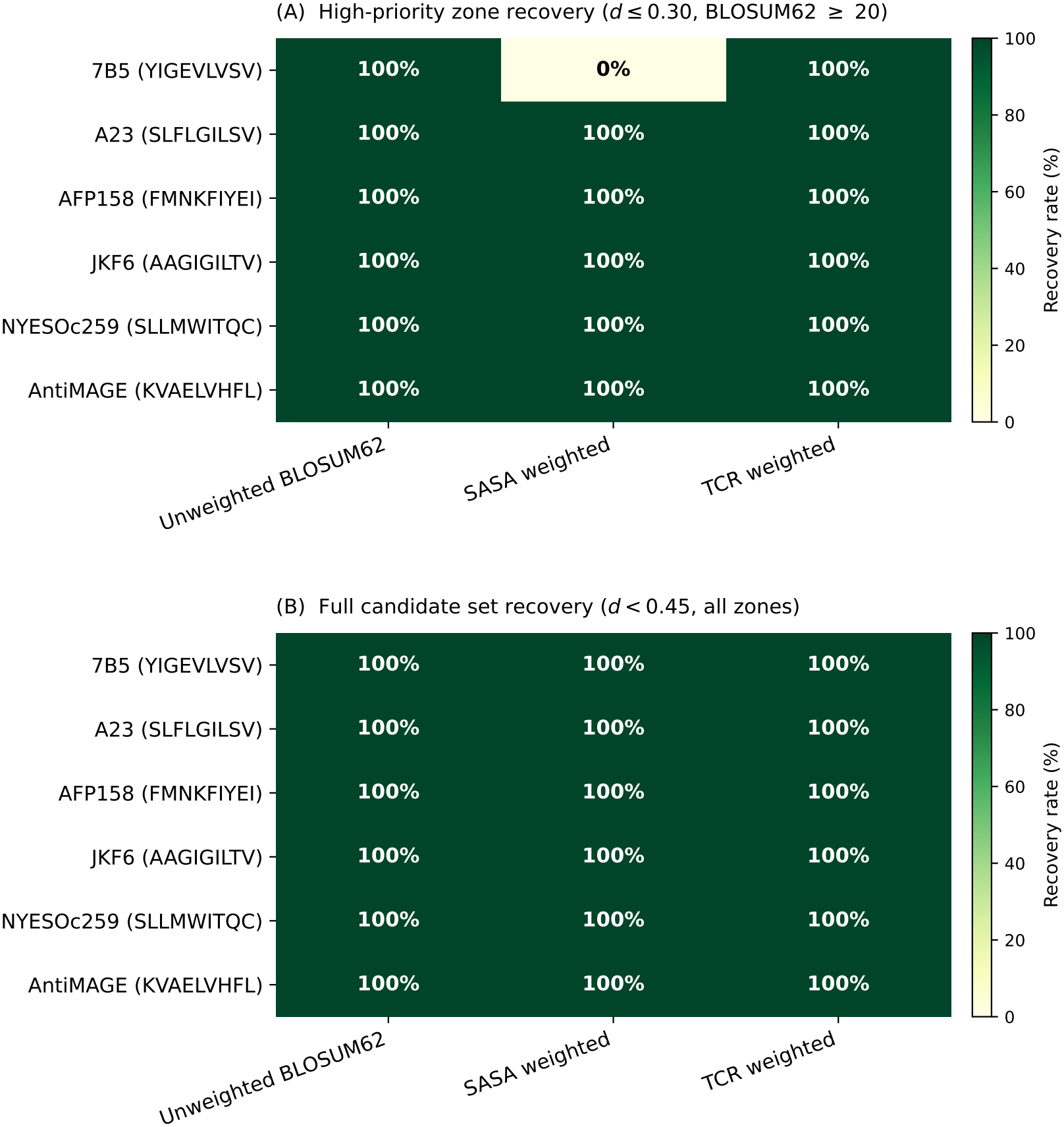
Recovery of known cross-reactive peptides across three BLOSUM62 scoring schemes and six TCR control systems. (A) High priority zone recovery: fraction of known cross-reactive peptides classified at angular distance *d <* 0.30 and BLOSUM62 score *≥* 20. (B) Full candidate set recovery: fraction recovered anywhere within the retrieved candidate set (*d <* 0.45, all priority zones). Rows represent TCR control systems; columns represent scoring schemes. Unweighted BLOSUM62 assigns equal weight to all nine peptide positions. SASA-weighted and TCR-contact-weighted schemes apply per-position weights derived from solvent accessibility and TCR-contact frequency respectively Colour scale ranges from 0 % (white/yellow) to 100 % (dark green). (See Appendix for full description.)

**A Appendix**

### A.1 Boltz-1 Provides Competitive Accuracy and Practical Scalability for pHLA-A*02:01 Structure Prediction

Generating a reliable proteome-wide structural landscape requires accurate and scalable pHLA-A*02:01 structure prediction. We therefore compared four structure prediction tools: AlphaFold-3 [33], Boltz-1 [32], Chai-1 [34], and AlphaFold2 [35] via ColabFold [36] to identify an accurate and scalable peptide backbone prediction method. We assessed performance using 13 out-of-training-set peptides to evaluate generalisation and 150 in-training-set PDB peptides as a larger-scale validation benchmark. We assessed peptide backbone accuracy using RMSD (Å) (Eqn 1) and dihedral angular distance (*d*_ang_) derived from peptide backbone *ϕ*/*ψ* angles (Eqn 2–5). We used *d*_ang_ throughout to quantify backbone conformational differences, with lower values indicating greater similarity. This dimensionless metric is based on the sine and cosine representation of dihedral angles [37], where *d*_ang_ = 0.30 corresponds to approximately 17° deviation per torsion. We chose this simple geometric descriptor to maintain tractability at proteome scale. All four tools achieved comparable accuracy in the out-of-training-set benchmark, with no significant differences in RMSD or *d*_ang_ (Figure S1; Table S1). Boltz-1 showed low errors without outliers, while Boltz-1 and Chai-1 outperformed AlphaFold2/ColabFold in the larger in-training-set benchmark. Given its competitive accuracy, open-source availability, permissive usage terms, and computational efficiency, we selected Boltz-1 for all subsequent pHLA-A*02:01 structure predictions.

### A.2 Negative controls from the published TCR systems

The six TCR systems used as controls were each tested in the source studies against a panel of candidate peptides, every one of which was reported either as cross-reactive or as producing no response. This gives 33 target and tested-peptide pairs with an experimental verdict attached, 12 cross-reactive, 1 partially activating and 18 non-activating. We scored every pair by BLOSUM62 to the target and by the backbone angular distance between their predicted structures (Figure S2).

We found that the two measures are not interchangeable. FVGEDLVTI and SVGEVLQSV resemble YIGEVLVSV in sequence (+26) while adopting different backbone conformations (angular distance 0.67 and 0.70), and WLFFGITGL and FLEPTEQPL closely match their target backbone (angular distance 0.16 and 0.16) with little sequence similarity (+17 and *−*11). All four were non-activating. Thirteen of the fourteen reported cross-reactive peptides instead score well on both measures, falling within BLOSUM62 *≥* +20 and angular distance *≤* 0.30. Agreement on both is not sufficient, since nine of the eighteen non-activating peptides also fall within both gates, among them YIGQVLVTA at +32 and angular distance 0.10 and KVAELVEFL at +36 and 0.14.

### A.3 Dihedral Angle-Based Clustering Recovers Cross-Reactive Relationships better than Sequence-Based Clustering

We first clustered the experimental pHLA-A*02:01 set (*n* = 150) using amino acid composition (AAC) features, representing each peptide as a 20-dimensional vector of normalised residue frequencies and applying a greedy algorithm across *k* = 10–20 and distance thresholds of 0.1–1.0. Cross-reactive control peptides consistently failed to co-cluster by TCR binding profile across the full parameter range. At the best-performing configuration (*k* = 17), peptides recognised by the same TCR were split across multiple clusters: NYESOc259 peptides appeared in clusters 9 and 15; NYB peptides across clusters 1, 8, 11, and 15; AFP158 peptides between clusters 8 and 14; and 7B5 peptides between clusters 3 and 16 (Figure S3A).

We repeated clustering using Farthest-first traversal clustering [47] of backbone dihedral angles (*ϕ*/*ψ*) extracted from predicted pHLA-A*02:01 structures, representing each peptide as a 36-dimensional vector of sine and cosine projections of the nine backbone dihedral angles and applying a deterministic Gonzalez *k*-centre algorithm with medoid refinement (Eqn 6–9). At *k* = 14, the TCR cross-reactive controls co-clustered according to their known TCR binding profiles in the large cluster 1 basin and smaller clusters 12 and 14 (Figure S3B). We excluded ESK1 and Tebentafusp from this assessment as their engineered recognition formats violate the conformational similarity assumptions underlying the angular distance metric.

We then clustered a combined set of experimental and predicted structures (*n* = 300) to confirm consistency between the two. At *k* = 30, experimental and predicted structure pairs co-clustered consistently, with cross-reactive controls co-localising in clusters 1, 14, and 24 (Figure S3C). Sequence analysis within clusters confirmed that structurally grouped peptides spanned the full range of sequence divergence, including single-substitution variants (e.g., KMAELVHFL, KMVELVHFL, KVAELVHFL, KVAKLVHFL in cluster 7) and sequences sharing minimal identity (e.g., NVLLWITAL, QVNLWLAQI, SLLMWITQC, TLLLWLCQA in cluster 3). Dihedral angle clustering therefore recovered functional cross-reactive relationships that sequence based clustering failed to capture.

### A.4 Human Proteome Screening Identified 180,644 Non-Redundant pHLA-A*02:01 Structures for Peptidome Analysis

To generate the large-scale structural dataset, we fragmented the complete known human proteome from the UniProt (20,413 proteins) [48] into all possible 9-mer peptides, yielding 10,404,687 unique sequences. We then screened all sequences against HLA-A*02:01 with NetMHCpan 4.0 [49], which identified 150,572 strong binders and 274,023 weak binders. We retained all 150,572 strong binders and subsampled the weak binders at 1-in-10 to represent this class without inflating the dataset (27,402 peptides). To evaluate the accuracy of NetMHCpan 4.0, we applied it to the 150 experimentally validated PDB pHLA-A*02:01 structures. We found that the tool correctly classified 73.9% (111*/*150) as binders (62.1% strong, 11.8% weak), but assigned 26.1% (40*/*150) as non-binders despite all 150 being confirmed experimental binders. To recover peptides likely missed by binding affinity prediction, we retrieved 2,670 peptides identified by mass spectrometry (MS) elution from HLA-A*02:01 from HLA-Atlas and added these to the dataset. After we removed redundant sequences across all three sources, the final dataset comprised 180,644 unique pHLA-A*02:01 sequences, which we structurally predicted using Boltz and quality-controlled. (Figure S4).

### A.5 Anchor Residue QC Scoring Validates Predicted pHLA-A*02:01 Structures

To validate predicted pHLA-A*02:01 structures, we developed a QC scoring system based on C*α*–C*α* distances between P2 and HLA residue 63 (pocket B) and between P9 and HLA residue 143 (pocket F), the pairs showing the shortest and most consistent anchor distances across the experimental dataset (Figure S5a). We fitted Gaussian distributions to 150 experimentally resolved structures and 150 predicted structures, yielding closely matched reference means of 6.71*±*0.49 Å and 6.70*±*0.39 Å for P2–HLA63, and 5.26*±*0.61 Å and 5.21*±*0.13 Å for P9–HLA143 respectively, representing 20% and 79% reductions in standard deviation in the predicted set (Figure S5b). We assigned each structure a quality score *S ∈* [0, 1] where *S* = 1 indicates perfect agreement with experimental anchor positioning (Eqn 10–13). When we applied this scoring system, 67.3% (101/150) of experimental structures scored 0.9–1.0 compared to 97.3% (146/150) of predicted structures (Figure S5c–d). The lower scored experimental structures reflected dataset variation rather than modelling errors (Figure S5f, top) while one predicted outlier scored 0.4–0.5 due to a clearly misplaced P2 residue (Figure S5f, bottom). The reduced variability in predicted structures suggests they produce more uniform anchor positioning than the experimental dataset, reflecting limited capture of the full structural flexibility present in experimentally determined complexes.

We then validated the scoring system by comparing each predicted structure’s QC against their corresponding backbone RMSD to their related experimental structure using a 1.0 Å threshold. Structures scoring 0.9–1.0 achieved a mean RMSD of 0.49 Å, those scoring 0.8–0.9 and 0.7–0.8 showed intermediate accuracy with mean RMSDs of 0.90 Å and 0.56 Å respectively, and the single structure scoring 0.4–0.5 exhibited the highest deviation at 3.62 Å (Figure S5e). The Pearson correlation between QC score and RMSD was *r* = *−*0.53, and confusion matrix evaluation at a QC threshold of 0.5 yielded 138 true positives, 11 false positives, 0 false negatives, and 1 true negative, giving an overall accuracy of 92.7% with no false negatives. The 11 false positives (7.5% of high-scoring structures) reflect a sensitivity bias that prioritised recovery of accurate structures over rejection of borderline cases. Sequence and structural inspection of each QC group confirmed that score variation corresponded to interpretable differences in anchor residue positioning (Figure S5f).

### A.5.1 Large-Scale Quality Assessment of 180,644 Predicted Structures

We applied the validated scoring system to all 180,644 predicted pHLA-A*02:01 structures. For P2–HLA63 distances, predicted structures maintained near-identical central positioning to the experimental reference (*µ* = 6.66 *±* 0.12 Å vs 6.71 *±* 0.49 Å experimental), representing a 76% reduction in standard deviation. P9–HLA143 distances showed similarly tight clustering (*µ* = 5.22 *±* 0.13 Å vs 5.26 *±* 0.61 Å experimental), a 79% reduction in standard deviation (Figure S6a). A total of 99.8% (180,142/180,644) of predicted structures achieved QC scores of 0.9–1.0, with a further 0.1% (244/180,644) scoring 0.8–0.9, and fewer than 0.1% (64/180,644) falling below 0.8 (Figure S6c–d).The small fraction of structures scoring below 0.9 were predominantly derived from mass spectrometry elution data and contained proline at anchor positions P2 or P9 which disrupted the standard backbone geometry at these positions, producing C*α*–C*α* distances that deviate from the experimental Gaussian fitted to canonical anchor residues (Figure S6e). These represent structurally valid predictions of non-canonical anchor conformations rather than prediction failures, as confirmed by visual inspection of the backbone geometry and sequence logos for each score bin, which showed well-formed structures with realistic side-chain orientations (Figure S6D). All 180,644 structures were retained for downstream clustering.

### A.6 Evaluating Conformational Resolution at *k* = 150

We initially clustered at *k* = 25, where the majority of peptides collapsed into a single dominant cluster, and incrementally increased *k* to 150, at which point cluster size distributions stabilised sufficiently for formal evaluation. To assess whether *k* = 150 provided adequate conformational resolution, we performed two analyses on the largest cluster (cluster 0, *n* = 86,579, 47.9% of *N* = 180,644). We applied farthest-first subclustering to a 20,000-peptide subsample, tracking the maximum covering radius as *k* increased. Rather than the rapid plateau expected of a conformationally tight cluster, we observed continuous decrease from 0.580 at *k* = 1 to 0.162 at *k* = 800 (72% reduction) with no plateau, indicating unresolved conformational sub-groups (Figure S7a). Pairwise backbone angular distances within cluster 0 corroborated this: the within-cluster distribution (80,000 pairs; median = 0.275, p95 = 0.397) substantially overlapped with the global random-pair distribution (120,000 pairs; median = 0.425, p95 = 0.792), confirming that cluster 0 was not a tight conformational family (Figure S7b). By contrast, the five next-largest clusters were substantially more cohesive: C122 (*n* = 14,592, p95 = 0.310), C116 (*n* = 5,657, p95 = 0.317), C86 (*n* = 9,833, p95 = 0.347), C135 (*n* = 12,213, p95 = 0.358), and C98 (*n* = 6,713, p95 = 0.365), with cluster 0 accounting for 47.9% of all peptides while the nine next-largest each contributed 1.4%–8.1% (Figure S7c). We therefore retained *k* = 150 as the working resolution, treating cluster 0 as a conformationally broad basin encompassing the most common HLA-A*02:01 peptide backbones. We also saw that increasing *k* further produced arbitrary subdivisions of this basin rather than biologically meaningful groupings.

### A.7 Off-Target Peptides Co-cluster with Their Targets on the HLA-A*02:01 Conformational Landscape

Across the six TCR systems, the majority of known cross-reactive peptides co-clustered with their targets on the pre-computed HLA-A*02:01 conformational landscape despite substantial sequence variation relative to their targets. Angular distances between off-target peptides and their corresponding target ranged from 0.06 to 0.39, and angular distances to their assigned cluster medoids fell within a similarly compact range of 0.10 to 0.27. This consistent co-clustering across structurally and immunologically diverse TCR systems confirms that the backbone conformational landscape captures the structural similarity underlying cross-reactivity and that the multi-cluster retrieval strategy is necessary to recover off-target peptides whose target falls near a cluster boundary (Figure S8).

### A.8 Cluster-level retrieval produces a separation between conformationally compatible and incompatible peptides

We show the angular distance from each target’s cluster medoid to all 150 cluster medoids in the HLA-A*02:01 peptidome, plotted against the BLOSUM62 score of each medoid sequence relative to the target (Figure S9). Across all six targets, the retrieved medoids (red) are tightly clustered at low angular distances, while the excluded medoids (grey) are displaced to larger distances with no overlap near the threshold boundary. The number of retrieved clusters ranges from 4 for AAGIGILTV, which belongs to a rare conformational cluster, to 11 for targets whose cluster lies within the dominant extended-chain basin. In no case does an excluded medoid fall close to the retrieval boundary with a high BLOSUM62 score, which would indicate a missed chemically plausible candidate. This confirms that the *T*_basin_ = 0.45 threshold produces a genuine separation in backbone conformational space and that the cluster-level retrieval step does not discard High-priority candidates.

### A.9 Conformational Basin Covers Experimentally Observed Peptide Backbone Variability

To evaluate whether the angular threshold used for multi-cluster search captures experimentally observed peptide conformational variability, we analysed 84 unique peptide sequences with multiple structures using pairwise angular distances computed from backbone *ϕ/ψ* dihedral angles (Figure S10). Across all same-sequence comparisons (n = 1537), 75.2% of distances fell within the *T*_basin_ = 0.45 threshold (median = 0.233), indicating that most structural variability is local. Similar behaviour was observed within individual structural contexts, with 77.8% of TCR-derived comparisons (n = 198) and 77.0% of pHLA-only comparisons (n = 1008) falling within the basin. For peptides observed in both TCR-derived and pHLA-only contexts (27 sequences; n = 331 cross-comparisons), 68.3% of distances remained within the threshold (median = 0.323), with 19/27 sequences (70.4%) showing median cross-context distances below 0.45. To further assess coverage, nearest-neighbour comparisons showed that 92.9% of same-sequence structures had at least one alternative conformation within the basin, while 79.7% of TCR-derived structures and 63.1% of pHLA-only structures had a corresponding structure in the alternate context within the threshold. Together, these results demonstrate that while peptides of the same sequence can adopt multiple conformations and undergo TCR-associated changes, the majority of experimentally observed backbone variability remains within the conformational basin used for multi-cluster search.

### A.10 Structural and Sequence-Based Prioritisation Across Six TCR Control Systems

We applied the five SCoPE^TCR^ priority regions to the retrieved candidates across all six TCR control systems. Despite differences in the conformational landscapes and candidate populations surrounding each target, all experimentally validated off-target peptides fell within the High-priority region (Figure S11). These results support the use of the selected structural and sequence similarity thresholds for candidate prioritisation across the control systems.

### A.11 Selection of BLOSUM62 positional weighting scheme

We evaluated three per-position BLOSUM62 weighting schemes against the twelve known cross-reactive peptides drawn from the six TCR control systems used in the main analysis (Figure S12). Unweighted BLOSUM62 assigns equal weight to all nine positions. SASA-weighted scoring up-weights positions with relative solvent-accessible surface area above 25 %, on the assumption that exposed positions contribute more to TCR contact. TCR-contact-weighted scoring assigns weights derived from positional contact frequency observed across TCR–pHLA structural data. Under the full candidate set criterion (broad recovery, panel B), all three schemes recovered every known cross-reactive peptide across the six systems (100 %). Under the high priority zone criterion (strict recovery, panel A), unweighted BLOSUM62 and TCR-contact-weighted scoring both recovered all 12 peptides (100 %), while SASA-weighted scoring recovered 11 of 12 (92 %), missing SVGSVLLTV for the 7B5 (YIGEVLVSV) system. Unweighted and TCR-contact-weighted scoring were therefore identical across every system under both criteria. We adopted unweighted BLOSUM62 as the default for the retrospective control system analysis because it matches the best-performing scheme without requiring prior knowledge of TCR contact geometry, which is not available for all systems. Position-weighted variants are provided as supplementary outputs.

